# Motor-unit organization of the pelvic organs during voiding

**DOI:** 10.64898/2026.12.02.770951

**Authors:** Masahiro Kawatani, Fang Liu, Yufen Zhang, Hugo P Greenhill, Lite Yang, Ashlee Van Driesen, Jahnia T Harrigan, Hannah J Hahm, Monique Heitmeier, Vijay K. Samineni

## Abstract

Voiding requires coordinated activity of the bladder and of the two striated muscles, the external urethral sphincter (EUS) and the abdominal wall, but the activity of their individual motor units has not been recorded in awake animals and how this activity is altered in pathological state like cystitis is unknown. We recorded motor units from the EUS and the external oblique (EO), the outermost muscle of the abdominal wall, with flexible multichannel Myomatrix arrays, together with bladder pressure monitoring in awake male mice. In control mice, the two muscles were active at distinct phases of the voiding cycle: EUS motor units responded before and after the voiding burst, whereas EO units responded almost exclusively during the burst. Spontaneous movement recruited the same units during voiding. In mice with acute cystitis, EO units responded before voiding occurred, and these units also recruited between voids, and EO units were also modulated more strongly at movement onset. These findings provide temporal coordination of sphincter and abdominal activity at the motor-unit level across voiding and movement in awake mice, and of its reorganization in cystitis.

## INTRODUCTION

Urination requires coordinated activity of the bladder and the striated muscles that control urine release. The external urethral sphincter (EUS) muscle, also known as the urethral rhabdosphincter muscle, controls final urine output through urethral closure^1–4^, and the abdominal muscles contribute to urine expulsion through abdominal pressure increase^5–9^. In rodents, the EUS exhibits tonic activity before voiding, phasic bursting during urine expulsion, and sustained activity after bladder contraction^3,4^. Abdominal EMG recordings during voiding show they are synchronized to EUS bursting^5^, abdominal-wall chemodenervation and neuromuscular blockade reduce voiding efficiency in anesthetized rats and mice^6,7^, and notably abdominal-pressure recordings show an abdominal contribution to voiding pressure in conscious rats^8,9^. These roles were established by recording or manipulating whole muscle groups of organs. However, none of these approaches show how individual abdominal motor units are recruited. For the EUS, individual motor units have been recorded, but only in urethane-anesthetized mice^10^, and anesthesia alters sphincter activity and voiding dynamics^11–13^. Recording individual motor units identifies each unit’s participation and shows whether the same units coordinate different behaviors. Importantly, it identifies how individual sphincter and abdominal motor units behave during voiding and spontaneous movement in awake animals.

Experimentally-induced cystitis offers a way to explore how sphincter and abdominal muscle activity changes during bladder inflammation. In rodents, cystitis enhances the visceromotor response (VMR), the abdominal EMG response evoked by bladder distension that is widely used to assess bladder nociception^14^, along with other signs of bladder hypersensitivity, such as increased von Frey responses^15–21^. Bladder irritation with intravesical acetic acid enhances the abdominal EMG response during voiding^5^. The VMR, however, is evoked by graded distension pressures under light anesthesia. Whether cystitis alters the activity of abdominal motor units during the animal’s own voiding cycles, between voids, and during spontaneous behavior has not been examined.

Here, we used flexible multichannel Myomatrix arrays^22^ to record the EUS and external oblique (EO), the outermost muscle of the abdominal wall, together with bladder pressure and video-tracked spontaneous movement, in awake male mice one day after cyclophosphamide (CYP) induced cystitis. We first define the organization of whole-muscle EMG and single motor units of the two muscles across the voiding cycle and during spontaneous movement in control mice and then show how this organization is altered in acute cystitis. We find that the two muscles are recruited at distinct phases of voiding by motor units that spontaneous movement also engages, and that acute cystitis recruits abdominal units outside voiding.

## RESULTS

### Simultaneous recording of sphincter and abdominal EMG and bladder pressure in awake behaving mice

We used Myomatrix arrays, which have four flexible threads with eight electrode contacts each, and placed the threads in the right and left EUS, the EO, and the colonic wall of adult male mice. Recordings were made in freely moving awake animals (Figure 1A, B). The colonic EMG activity was recorded as a negative control to test whether voiding-related signals were specific to the EUS and EO. Mouse behavior was monitored in a behavioral chamber equipped with two behavioral cameras and a voiding camera that visualized urine under ultraviolet (UV) illumination. Bladder pressure was recorded through a catheter during continuous saline infusion (0.02 mL/min; Figure 1B). The eight contacts of each thread form four bipolar channels, whose root-mean-square (RMS) envelopes are averaged to produce one envelope per thread (Figure 1C). Voiding was accompanied by prominent phasic bursting activity in the EUS, and voids were identified as EUS bursts, as confirmed by visual inspection of the EMG (Methods). These bursts corresponded to voiding behavior recorded with the voiding camera, as urine appeared on the filter paper in 122 of the 131 bursts recorded on video (93%; 79–100% per mouse), compared with 22% for the same bursts shifted to random times (p = 0.008; Methods). The remaining nine could not be judged because urine might have overlapped with earlier spots or the urine volume was too small to be seen. Conversely, every void seen on video (122 of 122) was preceded by an EUS burst activity. Urine reached the paper 0.73 s after burst onset (median; interquartile range 0.50– 1.05 s; range 0.18–2.02 s), always before burst offset (Figure 1C). In five control mice, bladder pressure recordings showed repeated filling and voiding cycles (9–24 voids per recording) while activity was recorded from the right EUS, left EUS, and EO (Figure 1C). The inter-contraction interval (ICI) was 202 ± 84 s (mean ± SEM over mice; range 50–422 s; Table S1), EUS bursts lasted 3.1 ± 0.6 s, and pressure was 28 ± 3 cmH2O at burst onset and peaked at 33 ± 2 cmH2O. During each void, phasic activity appeared in both EUS recordings and in the EO (Figure 1C; Figure 2A), which we next quantified.

**Figure 1.**
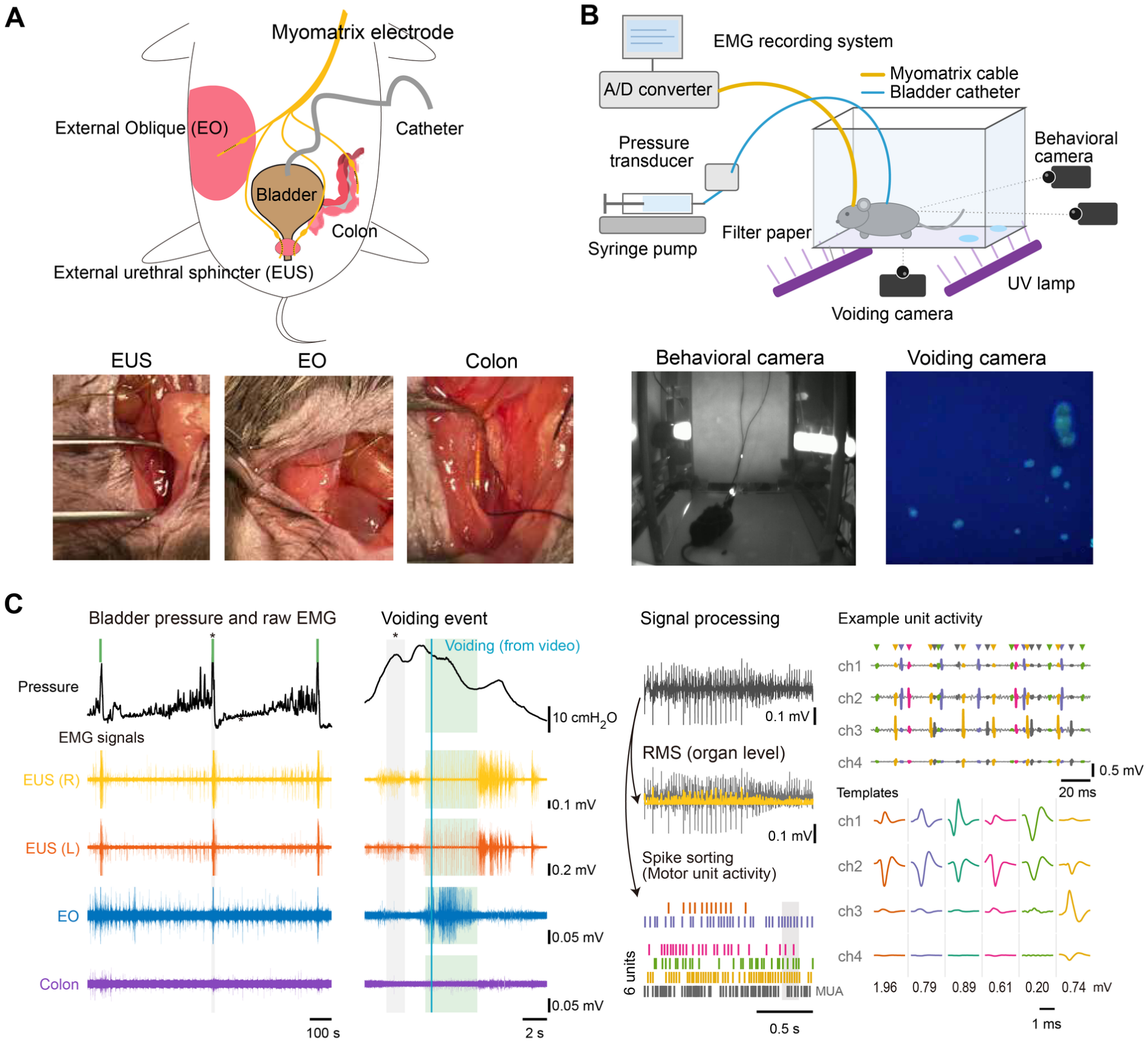
Myomatrix recording configuration and signal processing. **(A)** Myomatrix arrays were inserted into the external urethral sphincter (EUS), the external oblique (EO), and the colonic wall; bottom, the three implantation sites during surgery. **(B)** Awake cystometry in a behavioral chamber: saline was infused into the bladder through a catheter (0.02 mL/min) while bladder pressure and the electrode signals were recorded; behavioral cameras viewed the mouse from the side and the front, and a voiding camera below the chamber detected urine spots on filter paper under UV light; bottom, example frames of the side behavioral camera and the voiding camera. **(C)** Representative recorded signals and their processing. First column, bladder pressure and the raw EMG (bipolar pairs of each site averaged; 10-Hz high-pass only) of the right and left EUS, the EO, and the colon over three voids; green ticks, EUS burst. Second column, the same signals around one burst (green); cyan line, the first frame in which urine appeared on the filter paper (voiding camera), 0.51 s after burst onset. Third column, the right EUS trace before burst (gray band and asterisk in the first two columns): the 350–7000-Hz signal, its 2-ms RMS envelope averaged over the bipolar pairs (RMS, organ level; the EMG amplitude of Figures 2 and 5), and the spikes of the six sorted single motor units (colors) and of the multi-unit activity (gray; Figure S3). Fourth column, the four bipolar channels of the right EUS with the spikes of each unit (colors; triangles above), and the template waveform of each unit on each channel (numbers, peak-to-peak amplitude on its largest channel, mV).

**Figure 2.**
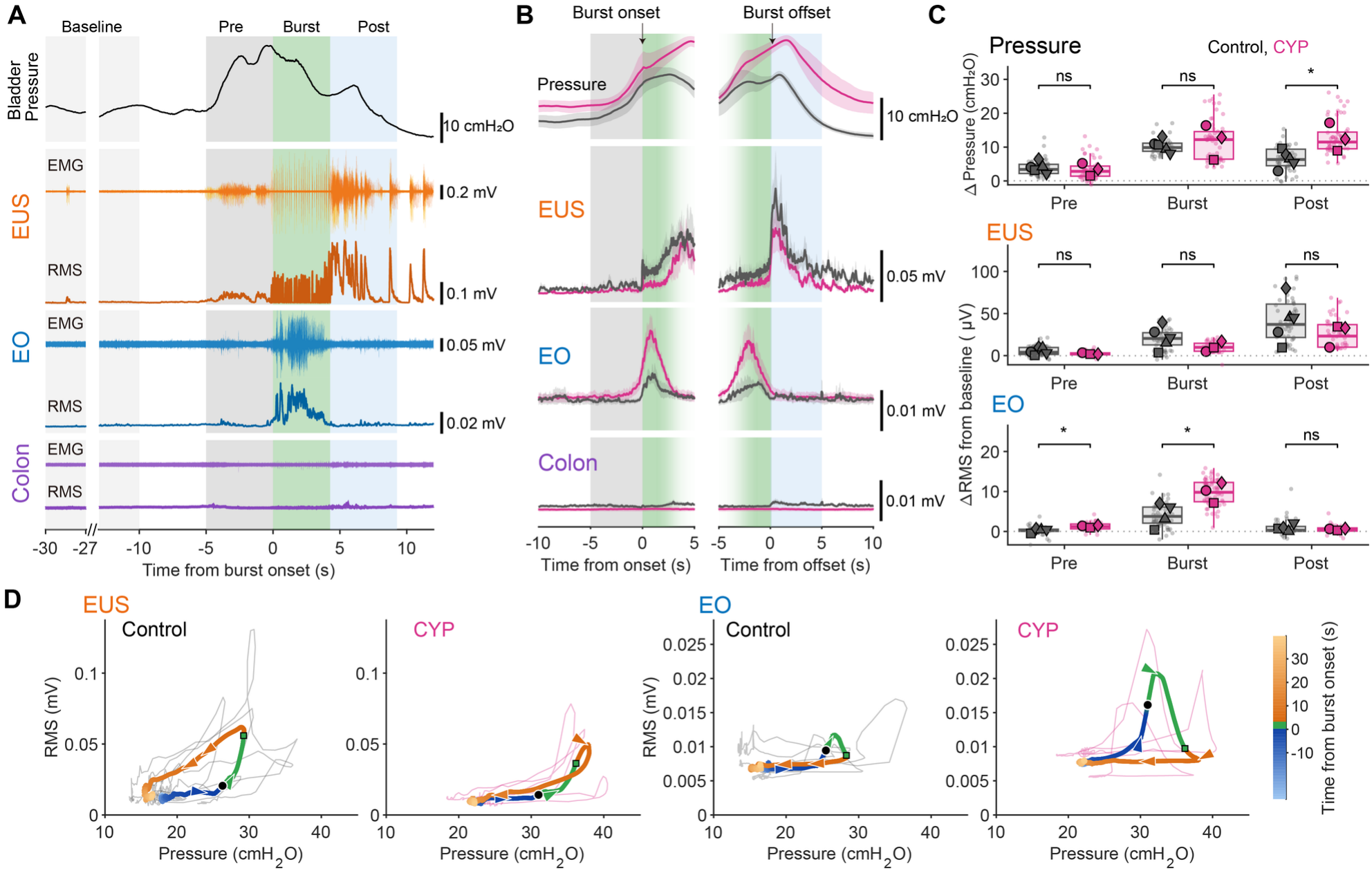
EUS and EO (abdominal) EMG during awake cystometry in control and CYP-treated mice. **(A)** Representative traces around a voiding event: bladder pressure, and the EMG (350-7000 Hz, bipolar pairs of a site averaged) and its RMS of the EUS, EO, and colon, with the windows; the baseline is shown by its first and last 3 s. **(B)** Pressure and RMS aligned to burst onset (left) and offset (right), mean ± SEM over mice; arrows indicate burst onset and offset. **(C)** Bladder pressure and mean RMS of the EUS and EO in Pre, Burst, and Post minus the baseline of each void; small dots, voids; large symbols, mean of each mouse; boxes, quartiles of the voids of each group (whiskers, 1.5 times the interquartile range). Control vs CYP, linear mixed model over the voids with mouse as a random intercept. **(D)** Pressure-RMS trajectories from 30 s before to 40 s after burst onset: thin lines, mean over the voids of each mouse; thick lines, mean over all voids of the group, colored by time (scale at right); circle, burst onset; square, median burst offset. Control, gray (5 mice; EO, 4); CYP, magenta (3 mice; colon, 2; the EO of one CYP mouse from one of its two arrays, Methods). *p < 0.05; ns, not significant.

### Each muscle occupies a distinct phase of the voiding cycle

To compare the temporal organization of the EMG signals, we aligned the EMG of each site to EUS burst onset and offset (Figure 2A, B) and measured the change in its amplitude (RMS) in the 5 s before onset (Pre), during the burst, and in the 5 s after offset (Post) relative to a late-filling baseline (30–10 s before onset; Figure 2C). In control mice, EUS activity started increase before burst onset, increased further during the burst, and remained elevated after it (5.4, 21.5, and 41.7 µV above baseline; mean of 5 mice; p = 0.039 for Pre against baseline, 0.034 for Burst against Pre, and 0.023 for Post against baseline; linear mixed model over voids with mouse as a random intercept). EO amplitude increased mainly during the EUS burst (0.3, 4.2, and 1.0 µV; 4 mice). It was higher during the burst than before it in 48 of 50 voids and in all four mice, although the difference did not reach significance (p = 0.054). The colonic recording changed by less than 1 µV on average in every window in both groups (Figure 2A, B; Data S1).

We next related the amplitude to bladder pressure in each phase of the cycle (Figure 2D; Figure S1D). Before voiding, EUS amplitude rose with pressure in all five control mice (1.0 µV/ cmH2O in the 30 s before onset; p = 0.016 against zero, linear mixed model over voids with mouse as a random intercept). It fell with pressure in the 30 s after offset (3.8 µV/cmH2O; p = 0.024). In contrast, the EO slope before voiding was small and did not differ from zero (0.05 µV/cmH2O; range across mice, −0.11 to 0.13; p = 0.43). It was smaller than the EUS slope in the same voids (p = 0.033) and did not differ from the slope of the colonic recording (0.05 µV/cmH2O; p = 0.95; Data S1). During the burst, neither slope differed from zero (EUS, 2.8 µV/cmH2O, p = 0.16; EO, −0.9 µV/cmH2O, p = 0.20). Therefore, before voiding, EUS activity changed with bladder pressure, whereas EO activity did not change detectably in control mice. Together with the increase in EO amplitude during the burst, these patterns suggest that EUS activity is graded with bladder pressure, whereas the EO is recruited transiently at the onset of voiding.

### Acute cystitis increases abdominal activity before voiding

We next compared the five control mice with three mice recorded one day after a single injection of cyclophosphamide (CYP; 200 mg/kg, i.p.), which causes acute bladder inflammation in mice^19,23,24^. We did not detect a difference between the groups in the cystometric parameters (Figure S1A) or in the duration and internal structure of the EUS burst (Figure S1B, C; Data S1). We then compared bladder pressure and the voiding-related EMG of the EUS and EO between the groups (Figure 2B, C). We did not detect a difference in the rise of bladder pressure before or during the burst (3.4 vs 4.0 cmH2O above baseline in Pre, p = 0.65; 11.8 vs 10.5 cmH2O in Burst, p = 0.60; linear mixed model over voids with mouse as a random intercept), but pressure was higher post-burst in CYP mice (12.8 vs 6.4 cmH2O in Post; p = 0.032). EUS amplitude did not differ significantly between the groups in any window (p = 0.24–0.37; Figure 2C).

EO amplitude, in contrast, was larger in CYP mice before burst onset (1.30 vs 0.28 µV; p = 0.030; linear mixed model over voids with mouse as a random intercept) and during the burst (9.8 vs 4.2 µV; p = 0.046), and the mean of every CYP mouse exceeded that of every control mouse in both windows. In CYP mice, EO amplitude was above baseline both before and during the burst (p = 0.018 and 0.021; linear mixed model testing the change from baseline against zero). EO amplitude did not differ between the groups after the burst (0.55 vs 0.95 µV; p = 0.47; Figure 2C). Before voiding, the slope of EO amplitude on bladder pressure did not differ significantly between the groups (0.32 vs 0.05 µV/cmH2O; p = 0.067; Figure 2D; Figure S1D). EO activity was higher in the windows where pressure did not differ, and pressure was higher in the window where EO activity did not differ. Thus, the larger EO activity of CYP mice was not accompanied by a higher bladder pressure. The higher pressure after the burst may reflect slower or incomplete relaxation of the inflamed bladder as reported in rats with CYP-induced cystitis^25^. We did not measure residual volume and therefore cannot exclude incomplete emptying.

### Single motor units of the EUS and EO occupy complementary phases of the voiding cycle

We next analyzed the activity of individual motor units around voids. To isolate them, spikes were detected on the bipolar channels, clustered, and curated manually (Methods; Figure S2). Units were categorized as single units or the multi-unit clusters (Figure S3B–K) and analyzed separately. Within EUS bursts, spikes were not spread evenly in time but grouped into brief, synchronized discharges recurring at 4–12 Hz, in which the potentials of many units overlapped, only few spikes could be assigned to single units (Figure S3A). Single EUS units could thus be isolated primarily before and after bursts, and EUS activity within bursts was predominantly multi-unit activity. We obtained 53 EUS units from five control mice and 30 from three CYP mice, and 28 EO units from three control mice and 25 from three CYP mice (Table S1). Waveforms were stable across each recording and around voids (Figure S2).

Figure 3A shows all units of a control mouse and a CYP mouse on the same time scale, together with bladder pressure and body movement. EUS units fired around each void. In control mice, most EUS units were excited after the void (37 of 53 units), and a smaller group was excited in the 5 s before burst onset (12 of 53; Figure 3B, C). Accordingly, the population firing of EUS units increased before the burst and peaked after it (Figure 3F), replicating the time course of the whole-muscle EUS EMG (Figure 2B, C). Nearly all EO units were excited during the void (26 of 28; Figure 3D, E), and their population firing peaked during the void and remained low between voids (median 0.17 Hz; Figure 3H; Figure 4C). Over the voiding cycle, nearly all units of both muscles were locked to the cycle phase (EUS, 51 of 53; EO, 26 of 28; Figure 3G, I, J). Response types were defined by comparing each unit’s firing before, during, and after the void with late filling (30– 10 s before onset) across voids and assigning the excited period with the highest firing peak (Methods). Thus, EO units fired during the burst, the timing when urine is expelled, whereas the EUS units that could be isolated fired before and after it, as pressure returned to baseline. This complementary timing suggests that EO units assist urine expulsion and that these EUS units contribute to urethral closure around the void.

**Figure 3.**
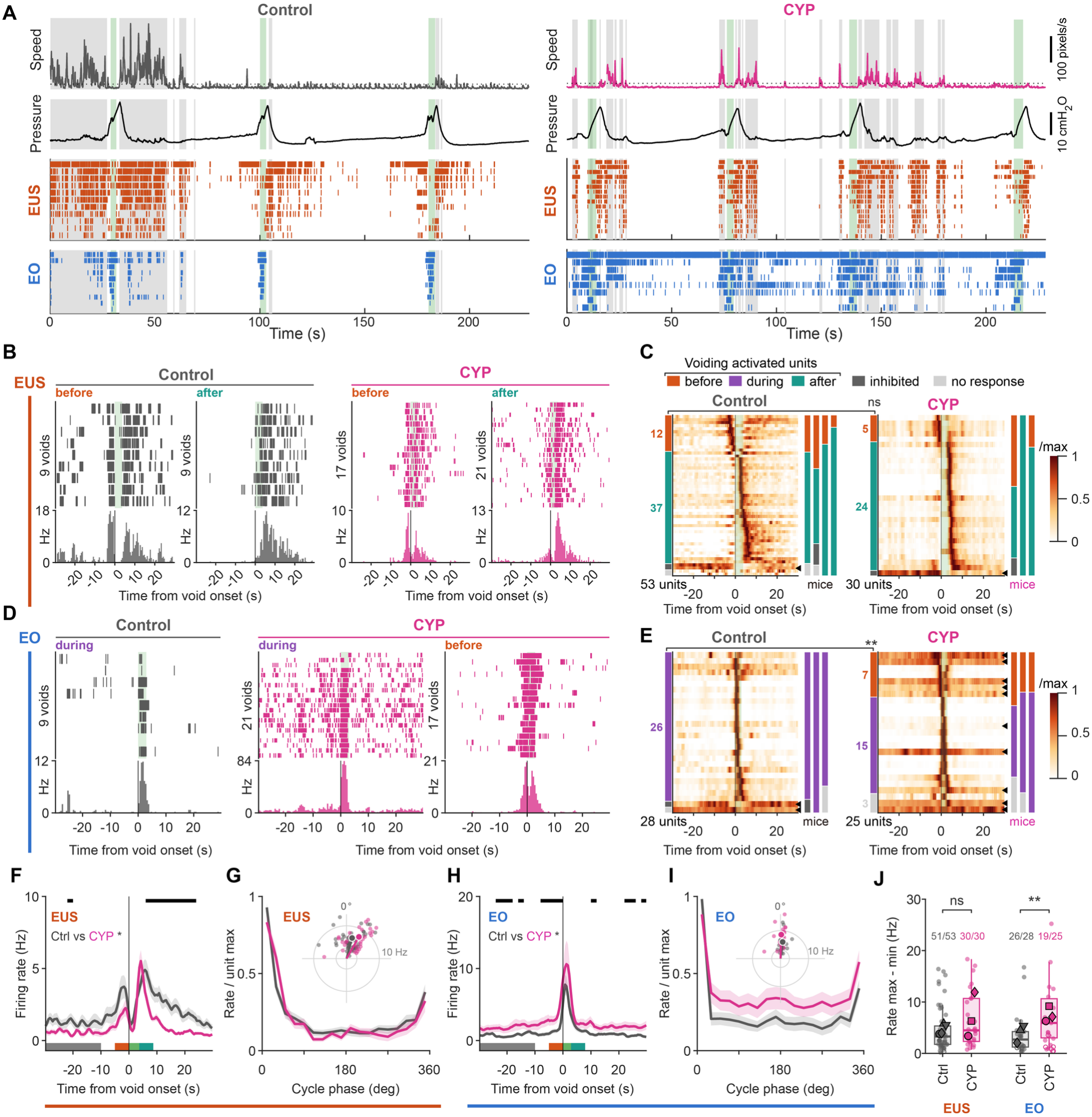
EUS motor units fire mainly after voids and EO units during voids, and acute cystitis recruits EO units before voids. **(A)** A control mouse and a CYP mouse on the same time scale: body speed (dotted line, movement threshold), bladder pressure, and spike rasters of all EUS (orange) and EO (blue) units of the mouse. Green, voids; gray, movement. **(B)** Example EUS units of control and CYP mice, one per common response type: spike rasters around void onset (one row per void; green, median burst) and firing rate. **(C)** Normalized firing rate of every EUS unit around void onset and grouped by response type (colored bar; numbers, units of each type); columns at right, response-type composition of each mouse with at least three units; triangles, units with intervoid firing (Figure 4B). Response types: excited before, during, or after the void, inhibited, or no response. Fisher–Freeman–Halton test of the response-type composition between groups. **(D)** Example EO units as in B. **(E)** Every EO unit as in C. **(F, H)** Population firing rate of EUS **(F)** and EO units **(H)** around void, mean ± SEM over units; colored bars below the axis, epochs used for classification (gray, late filling; orange, before; green, burst; teal, after); black bars, 2-s bins with a group difference (two-way repeated-measures ANOVA with units as subjects, Bonferroni-corrected post hoc tests); Ctrl vs CYP, main effect of group (F values in Data S1). **(G, I)** Firing across the voiding cycle (0°, void onset; 360°, next onset; EUS bursts left out), each unit scaled to its maximum; mean ± SEM over units. Insets: each phase-locked unit (Rayleigh test, p < 0.05) at its preferred phase; radius, cycle modulation. **(J)** Cycle modulation of every unit; filled, phase-locked units; open, not locked; numbers, locked/all units; boxes, quartiles of the locked units (whiskers, 1.5 times the interquartile range); large symbols, mean of the locked units of each mouse. Wilcoxon rank-sum test on the locked units. EUS, 53 units from 5 control mice and 30 from 3 CYP mice; EO, 28 and 25 units from 3 mice each. *p < 0.05, **p < 0.01; ns, not significant. Control, gray; CYP, magenta.

**Figure 4.**
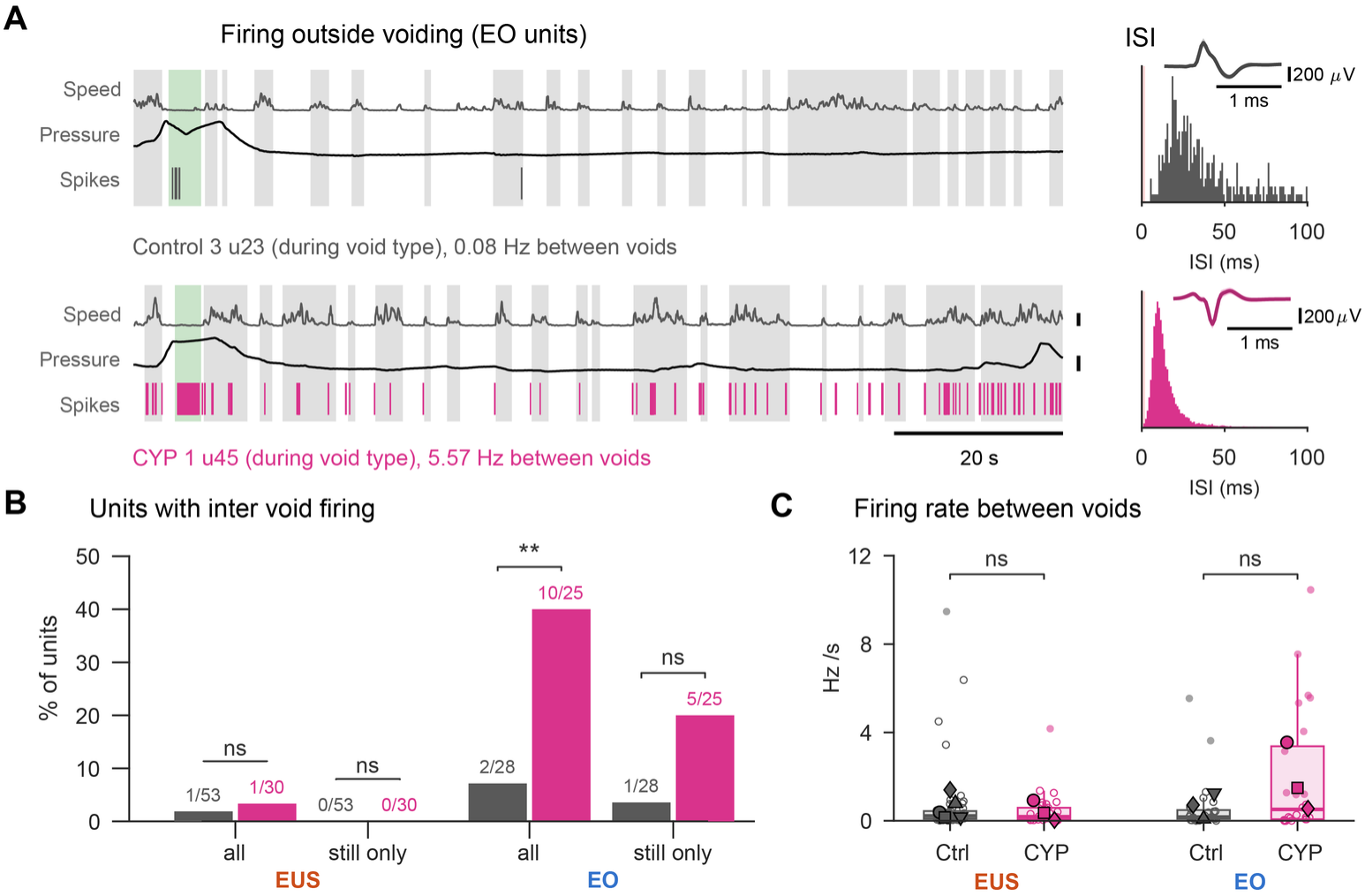
In CYP mice, a subset of EO units fires persistently between voids. **(A)** Representative EO units of the during-void type from a control (0.08 Hz between voids) and a CYP mouse (5.57 Hz): body speed (gray, movement), bladder pressure, and spikes (green, void); right, mean waveform ± SD and interspike-interval histogram. **(B)** Percentage of units with inter-void firing (spikes in at least 50% of the 1-s bins between voids), counted over all bins or only over the bins without movement (still only); numbers, units with inter-void firing/all units. Fisher’s exact test on the pooled units. **(C)** Firing rate of every unit between voids; filled, units with inter-void firing; boxes, quartiles (line, median; whiskers, 1.5 times the interquartile range); large symbols, mean of the units of each mouse. Wilcoxon rank-sum test on the units. Units as in Figure 3. **p < 0.01; ns, not significant. Control, gray; CYP, magenta.

### Acute cystitis recruits EO motor units before voids

In CYP mice, the EO contained units with a response type that was absent in control mice. Seven of the 25 EO units of CYP mice were most excited before void onset, compared with none of the 28 units of control mice (Fisher’s exact test, p = 0.0031; Figure 3E). The response-type composition of EO units differed accordingly (Fisher–Freeman–Halton test on the pooled units, p = 0.0014), whereas that of EUS units did not (p = 0.79; Figure 3C). The population firing of EO units was higher in CYP mice (two-way repeated-measures ANOVA with units as subjects, 28 and 25 units from three mice each; main effect of group, F(1, 51) = 4.83, p = 0.033; Figure 3H). The difference was largest in the 2 s before void onset (3.1 Hz) and was present in every 2-s bin from 8 s before onset to onset (Bonferroni-corrected post hoc tests), although the group × time interaction was not significant (F(1.5, 78.3) = 0.92, p = 0.38). The modulation of phase-locked EO units over the voiding cycle was larger in CYP mice (Wilcoxon rank-sum test, p = 0.009; Figure 3J). Their preferred phase, however, remained at void onset in both groups (mean, 7° in control and 0° in CYP mice; Figure 3I). Thus, cystitis enhanced the recruitment of EO units around voids without a detectable shift in their preferred timing in the voiding cycle. It suggests that altered input from the inflamed bladder in cystitis condition amplifies the abdominal response, while the timing of the voiding motor command is preserved. By contrast, the population firing of EUS units was lower in CYP mice (53 and 30 units from five and three mice; main effect of group, F(1, 81) = 4.00, p = 0.049; Figure 3F). The difference was present in every 2-s bin from 6 to 24 s after void onset (1.1–2.0 Hz; Bonferroni-corrected post hoc tests), although the group × time interaction was not significant (F(3.2, 257.2) = 1.83, p = 0.14). Their modulation over the voiding cycle did not differ between the groups (Wilcoxon rank-sum test, p = 0.12; Figure 3J).

### Pre-void EO units of CYP mice also fire between voids

The higher EO firing of CYP mice extended into the interval between voids (Figure 3H, I). We refer to units with spikes in at least half of the 1-s bins between voids (from 15 s after a void to 10 s before the next) as showing inter-void firing (Figure 4A). Inter-void firing was found in 10 of 25 EO units of CYP mice and in 2 of 28 EO units of control mice (Fisher’s exact test, p = 0.007; Figure 4B), in every CYP mouse (one to six units per mouse). These units largely overlapped with the pre-void units: five of the seven pre-void EO units showed inter-void firing (triangles in Figure 3E). Thus, in acute cystitis, a subset of EO units fired between voids and increased their firing further before voiding. Because the change was confined to this subset, the median firing rate between voids did not differ between groups (0.52 vs 0.17 Hz; Wilcoxon rank-sum test, p = 0.26; Figure 4C, filled symbols). EUS units rarely showed inter-void firing (1 of 30 vs 1 of 53), and inter-void firing was consistently found throughout the cycle (Figure S4E–H).

Because the mice were moving freely between voids, we next asked whether inter-void firing depended on movement. When only the 1-s bins without movement were counted, 5 of the 25 EO units of CYP mice showed inter-void firing, compared with 1 of 28 units of control mice (Fisher’s exact test, p = 0.089; Figure 4B). Inter-void firing thus persisted at rest in some EO units of CYP mice, but part of it occurred during movement, prompting us to examine how the sphincter and abdominal units were engaged during spontaneous movement.

### Spontaneous movement recruits voiding-related EUS and EO units, and EO units are modulated more strongly in CYP mice

To analyze how unit activity was modulated by movement, we detected spontaneous movement using the two behavioral cameras setup, where we applied DeepLabCut pose estimation^26^ in the side view and motion energy calculation in the front view (Methods; Figure S5). Outside voiding, control mice moved for a median of 37% of the time (range 12–69%) and CYP mice for 12% (6–80%; Wilcoxon rank-sum test, p = 0.79). CYP mice initiated spontaneous movements less frequently (0.64 per min in CYP vs. 0.99 per min; p = 0.036; Figure 5A), consistent with the reduced activity of CYP-treated mice^27^. In both groups, the mice stopped moving shortly before void onset and resumed within about 5 s (Figure 5B).

**Figure 5.**
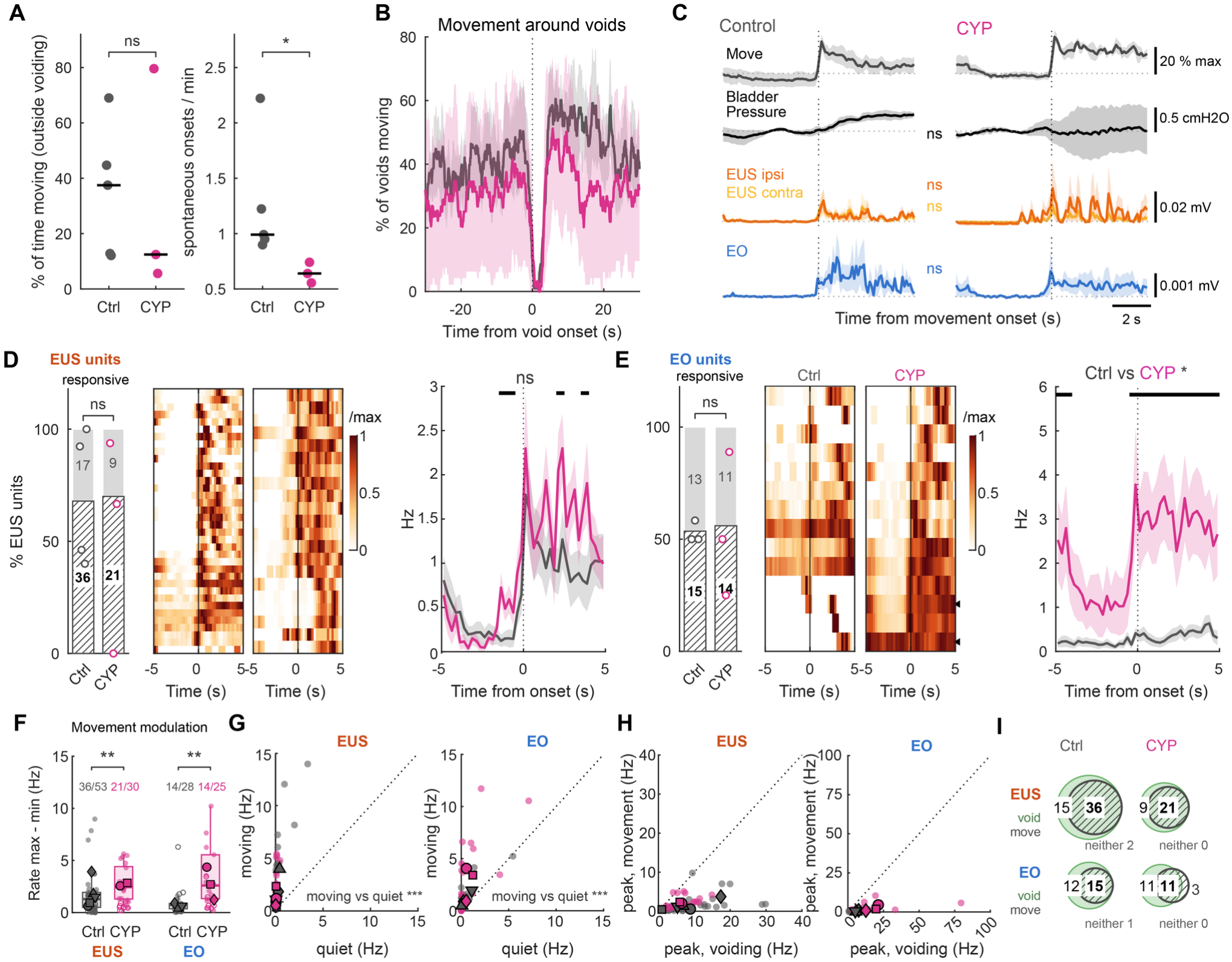
Spontaneous movement recruits the EUS and EO units that are active in voiding, and EO units respond more strongly in CYP mice. **(A)** Percentage of time moving and rate of spontaneous movement onsets of each mouse; lines, medians. Wilcoxon rank-sum test over mice. **(B)** Percentage of voids during which the mouse was moving, aligned to void onset, mean ± SEM over mice. **(C)** Movement (side-view motion energy, percentage of each recording’s 99th percentile), bladder pressure change, and the change in RMS of the ipsilateral and contralateral EUS and the EO, aligned to spontaneous movement onsets (dotted vertical line), mean ± SEM over mice. Control vs CYP, Wilcoxon rank-sum test over mice on the change at onset. **(D)** EUS units. Left, percentage of units responsive to movement (moving vs quiet; hatched, responsive; gray, not responsive; dots, mice). Fisher’s exact test on the pooled units. Middle, normalized movement-onset firing rate of every responsive unit. Right, population firing rate, mean ± SEM over units; black bars, 0.5-s bins with a group difference (two-way repeated-measures ANOVA with units as subjects, Bonferroni-corrected post hoc tests); Ctrl vs CYP, main effect of group (F values in Data S1). **(E)** The same for EO units; triangles, units with inter-void firing during quiet periods. One responsive EO unit of a control mouse had no spike within ±5 s of the onsets and is not included in E and F. **(F)** Movement modulation of each unit; filled, responsive units; open, not responsive; numbers, responsive units analyzed/all units; boxes, quartiles of the responsive units (whiskers, 1.5 times the interquartile range); large symbols, mean of the responsive units of each mouse. Wilcoxon rank-sum test on the responsive units. **(G)** Firing rate of every unit while moving against its rate during quiet periods; large symbols, mean of the units of each mouse; dotted line, equality. Wilcoxon signed-rank test over all units. **(H)** Peak firing rate during movement against peak firing rate during voiding for the units responsive to both; large symbols, mouse means; dotted line, equality. Wilcoxon signed-rank test on the movement–voiding index. **(I)** Units responsive to voiding (green) and to movement (gray hatching), area-proportional; numbers, units. Control, 5 mice (EO, 4 in C and 3 in D–I); CYP, 3 mice. *p < 0.05, **p < 0.01, ***p < 0.001; ns, not significant. Control, gray; CYP, magenta.

At spontaneous movement onsets (6–128 per mouse), bladder pressure increased by only 0.14 and 0.16 cmH2O (control and CYP medians), whereas EUS and EO amplitude rose within the first second (Figure 5C). These increases were small compared with those during voiding (median increase 0-1 s after onset in control mice: ipsilateral EUS 2.8 µV and EO 0.7 µV, vs 21.5 and 4.2 µV during the voiding burst; Figure 2C), and none of these responses differed between control and CYP mice (Wilcoxon rank-sum tests, p ≥ 0.57).

Most units fired more during movement. Each unit was classified as movement-responsive when its firing rate differed between movement and quiet periods more than expected by chance (circular-shift test; Methods). By this criterion, 36 of 53 EUS units in control mice and 21 of 30 in CYP mice were movement-responsive (Fisher’s exact test, p = 1.0). Similarly, 15 of 28 and 14 of 25 EO units were movement-responsive (p = 1.0; Figure 5D, E). In both EUS and EO units, firing rate was higher during movement than during quiet periods (EUS, median 0.69 vs 0.03 Hz, 83 units; EO, 0.74 vs 0.06 Hz, 53 units; Wilcoxon signed-rank tests, p < 10^−7^; Figure 5G). In units responsive to both voiding and movement, the peak firing rate during movement was lower than during voiding. Median movement-related peaks were 18% and 28% of the voiding peak in EUS units from control and CYP mice, respectively, and 5% and 10% in EO units (Wilcoxon signed-rank tests on the movement–voiding index, all p < 0.001; Figure 5H). These units accounted for nearly all movement-responsive units (EUS, 36 of 36 in control and 21 of 21 in CYP mice; EO, 15 of 15 and 11 of 14; Figure 5I).

Cystitis also changed how units were engaged by movement. In CYP mice, EO units fired more around movement onset (two-way repeated-measures ANOVA with units as subjects, 14 units per group; main effect of group, F(1, 26) = 7.23, p = 0.012; group × time, F(2.1, 55.7) = 5.40, p = 0.006; Figure 5E), and the movement modulation of responsive EO units (maximum minus minimum of the onset-aligned rate) was larger (median 2.59 Hz in CYP vs 0.72 Hz in control mice; Wilcoxon rank-sum test, p = 0.001; linear mixed model with mouse as a random effect, p = 0.039; Figure 5F), although the whole-muscle EO response at movement onset did not differ (Figure 5C). The movement modulation of responsive EUS units was also larger at the unit level (2.44 vs 1.29 Hz, p = 0.006; Figure 5F), but the mixed model did not support a group difference (p = 0.28), and the population firing of EUS units showed no main effect of group (F(1, 55) = 0.74, p = 0.39; Figure 5D). The group × time interaction was significant (F(3.6, 199.2) = 2.89, p = 0.028), with slightly higher firing in CYP mice from 1.5 s before movement onset (by up to 1.1 Hz; post hoc differences in 4 of 20 bins). In summary, these results suggest that cystitis strengthens the movement modulation of EO units, without changing the fraction of units engaged by movement.

## DISCUSSION

We recorded single motor units from the EUS and EO in awake mice during voiding and spontaneous movement and made three observations. First, in control mice, the two muscles occupied distinct phases of the voiding cycle, with EUS units firing before and after the voiding burst and EO units firing almost exclusively during the voiding burst. Second, spontaneous movement recruited mainly units that were also active around voiding, but at lower firing rates. Third, in acute cystitis, a subset of EO units fired before and between voids, and EO units were modulated more strongly at movement onset. Together, these observations define the motor-unit organization of sphincter and abdominal activity during voiding in awake mice and identify abdominal motor units recruited before and between voids in acute cystitis.

Cyclophosphamide-induced cystitis is a widely used model of the symptoms of interstitial cystitis/bladder pain syndrome, including urinary frequency and pain associated with urination^21,28,29^. In this and other cystitis models, bladder pain sensitivity is measured as the visceromotor response (VMR), the abdominal EMG evoked by graded bladder distension ^15–19^. The same abdominal muscles are recruited during voiding and contribute to urine expulsion^5–9^, but conventional EMG does not separate their motor units and is confounded by movement^30^, so how cystitis changes the motor-unit activity of the abdominal wall during spontaneous voiding has not been studied. In control mice, EO units fired almost exclusively during the voiding burst. In CYP-treated mice, by contrast, the EO recruited motor units that were most excited before voiding, which was absent in control mice, and interestingly most of these units were also excited between voids. This activity arose independently of noxious distension and occurred during the mouse’s natural voiding cycles. The recruitment of EO units before voiding may be a motor expression of discomfort that grows as the bladder fills, and their firing between voids may reflect ongoing visceral discomfort.

The Myomatrix arrays also allowed us to analyze motor-unit activity during spontaneous movement. At movement onset, EO units were recruited at rates below their voiding rates, and most were the same units active around voiding. These units thus serve both voiding and movement, and voiding drives them more strongly. In CYP mice, this response to movement was larger, with a movement modulation of EO units about 3.6 times that in control mice (median 2.59 vs 0.72 Hz). Together with EO motor unit recruitment pre voiding and firing between voids, indicating that EO motor-unit activity is sensitized in acute cystitis across behavioral states, possibly indicative of the enhanced VMR that is seen in models of bladder hypersensitivity^15–19^. Interestingly, EUS units were also recruited by spontaneous movement, again mainly the units active around voiding. To our knowledge, movement-related firing of identified EUS motor units has not been reported^12^. Because bladder pressure barely changed at the onset of movement, this activity is more likely driven by a command accompanying the movement than by bladder afferent activation^31–33^. Its timing suggests a feedforward closure of the urethra in response to the increase in abdominal pressure that accompanies movement, as in the urethral closure evoked by sneezing^34^. Such a mechanism may be clinically important for understanding how neuromodulation that enhances sphincter closure prevents urine leakage^34–36^. What drives this activity, whether a central motor command or afferents from peripheral sensory systems, and which circuits carry it to EUS motor neurons remain to be determined. Brainstem populations that control the urethral sphincter have been identified in mice ^37–39^, and combining their manipulation with motor-unit recordings during movement would be one way to explore the neural circuit in the future. Movement in awake recordings is usually treated as an artifact to be removed^30^. Here, spontaneous movement proved to be an important biological phenomenon in which the EUS units that burst during voiding are recruited, one that only an experiment on awake, behaving animals can reveal.

In control mice, EUS motor units fired around the bursting activity. Recruitment before the burst followed bladder pressure, as did whole-muscle EUS amplitude, and this agrees with the guarding reflex observed in EUS motor units of urethane-anesthetized mice, where units are recruited progressively as bladder pressure rises^10^. During the burst, there is brief sphincter discharge, while synchronized volleys at 4–12 Hz, peaking near 7 Hz (Figure S3A), close to the 6.5-Hz bursts have been described under anesthesia^10^. After the burst, most EUS unit activity in anesthetized mice dissipates as higher pressure at which they are recruited declines. In our awake mice, by contrast, most EUS units were highly excited after the burst and remained active while pressure declined. Part of this difference may reflect how the units were selected. In anesthetized mice, units were identified from a 30-s window of maximal muscle activation during voiding^10^, a procedure that favors units that exhibit firing during the burst over those during post voiding firing. One interpretation of the post-void firing in awake mice is that the sphincter actively closes the urethra at the end of voiding, rather than closing passively as bladder pressure falls. In CYP mice, the post-burst EUS discharge subsided earlier than in control mice. In our recent study^23^, *Trpc4*-expressing neurons in the spinal dorsal gray commissure formed synaptic contacts with EUS motor neurons and were suggested to be recruited to sustain post-void EUS activity. These neurons were less active in CYP cystitis, so a loss of this drive could shorten the post-burst discharge.

### Limitations of the study

The recordings for the study were obtained from adult male mice, as arrays could not be held in place in the EUS after surgeries in female mice, which could be due to the smaller EUS of female mice. Therefore, all interpretations from the study are restricted to males. Though the Myomatrix arrays were immensely impactful to conduct this study, they currently are not suitable for chronic recordings. Within these limits, the recordings show that single EUS and EO motor units can be tracked in awake mice across voiding and spontaneous movement, that acute cystitis increases the recruitment of EO units, and that EUS units are engaged by movement. They provide the basis for chronic recordings, for behavioral measures of pain in the same mice, and for manipulation of the circuits that drive these motor units.

## ACKNOWLEDGMENTS

This work was funded by a Takeda Science Foundation Postdoctoral Scholarship to M.K. and by the NIDDK R01DK128475, R01DK139386 and R01DK140445 to V.K.S. Myomatrix arrays were supplied by the Center for Advanced Motor BioEngineering and Research (CAMBER), which is supported by NIH grants U24NS126936 and R01NS109237. We would like to thank Dr. Janet Keast for the helpful discussion of the manuscript and experimental design. We also thank all the Samineni lab members for their help with manuscript preparation. During the preparation of this work, the authors used ChatGPT for copy editing the manuscript and Claude for help with code that was used in the data analysis.

## AUTHOR CONTRIBUTIONS

M.K. and V.K.S. designed the experiments. M.K., Y.Z., and F.L. performed the surgeries. M.K. and A.V.D. conducted the behavioral experiments. M.K. and H.P.G. analyzed the electrophysiology data. M.K., L.Y., A.V.D., H.J.H., J.T.H., M.H., and H.P.G. analyzed the behavioral data. M.K. and V.K.S. wrote the manuscript with input from all authors. V.K.S. supervised the project and acquired funding.

## STAR★METHODS

### Key resources table

#### Resource availability

##### Lead contact

Further information and requests for resources should be directed to and will be fulfilled by the lead contact, Vijay Samineni.

##### Material availability

This study did not generate new unique reagents.

##### Data and code availability

- Electrophysiological, cystometric, and video-derived data reported in this paper will be shared by the lead contact upon request.
- All original code (the MATLAB and Python analysis pipeline) will be deposited at zenodo and will be publicly available as of the date of publication. DOIs will be listed in the key resources table.
- Any additional information required to reanalyze the data reported in this paper is available from the lead contact upon request.

### Experimental model and study participant details

#### Animals and cyclophosphamide-induced cystitis model

Adult male mice (from 8 weeks to 4 month old) were used. C57BL/6J mice (strain #000664) and Ai213 mice (B6;129S6-Igs7tm213(CAG-EGFP,CAG-mOrange2,CAG-mKate2)Tasic/J; strain #034113) were purchased from The Jackson Laboratory, and colonies were maintained in our facility. All experimental procedures were approved by the Institutional Animal Care and Use Committee of Washington University School of Medicine and conducted in accordance with the National Institutes of Health guidelines for the care and use of laboratory animals. Cyclophosphamide (CYP, 200 mg/kg, i.p.) was injected one day before recording to induce bladder inflammation, as described previously^23,24^. Five saline-injected control mice and three CYP mice were analyzed. Because each array was used once, every mouse was recorded in a single session on the day of implantation.

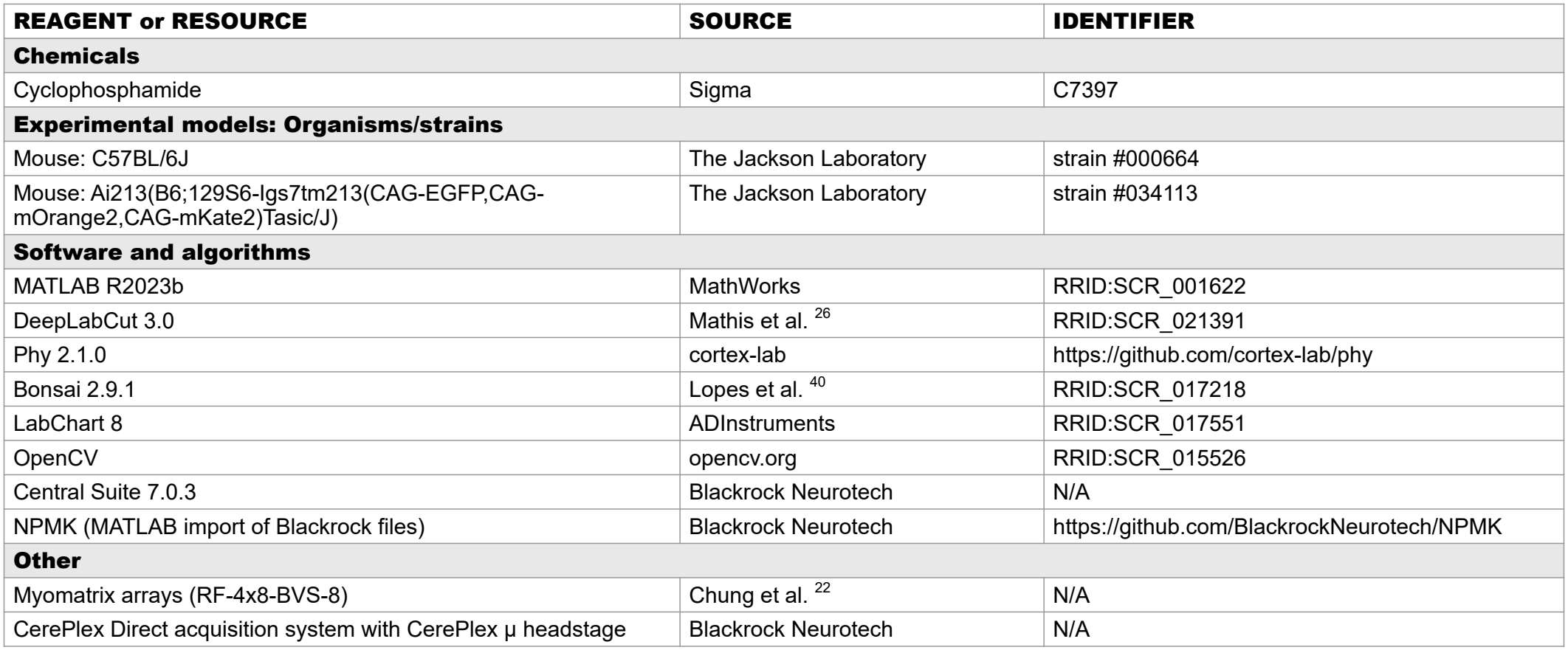

| **REAGENT or RESOURCE** | **SOURCE** | **IDENTIFIER** |
|---|---|---|
| **Chemicals** |  |  |
| Cyclophosphamide | Sigma | C7397 |
| **Experimental models: Organisms/strains** |  |  |
| Mouse: C57BL/6J | The Jackson Laboratory | strain #000664 |
| Mouse: Ai213(B6;129S6-Igs7tm213(CAG-EGFP,CAG-mOrange2,CAG-mKate2)Tasic/J) | The Jackson Laboratory | strain #034113 |
| **Software and algorithms** |  |  |
| MATLAB R2023b | MathWorks | RRID:SCR_001622 |
| DeepLabCut 3.0 | Mathis et al. <sup>26</sup> | RRID:SCR_021391 |
| Phy 2.1.0 | cortex-lab | https://github.com/cortex-lab/phy |
| Bonsai 2.9.1 | Lopes et al. <sup>40</sup> | RRID:SCR_017218 |
| LabChart 8 | ADInstruments | RRID:SCR_017551 |
| OpenCV | opencv.org | RRID:SCR_015526 |
| Central Suite 7.0.3 | Blackrock Neurotech | N/A |
| NPMK (MATLAB import of Blackrock files) | Blackrock Neurotech | https://github.com/BlackrockNeurotech/NPMK |
| **Other** |  |  |
| Myomatrix arrays (RF-4x8-BVS-8) | Chung et al. <sup>22</sup> | N/A |
| CerePlex Direct acquisition system with CerePlex µ headstage | Blackrock Neurotech | N/A |

### Method details

#### Electrode implantation surgery and Recordings

Myomatrix arrays (RF-4x8-BVS-8) with 32 contacts were implanted in the right and left EUS, the EO, and, as a negative control, the wall of the distal colon dorsal to the bladder, giving four bipolar pairs per site (Figure 1A). Of the five control mice, one had no EO electrode, in another no EO unit could be isolated, and one contributed only one EUS unit because only its left EUS was implanted. After surgery, the mice recovered from anesthesia on a heating pad until spontaneous movement returned. Recordings were made 2–4 h after the end of surgery, and each array was used for a single session. Under isoflurane anesthesia, the abdomen was opened through a midline incision. Each thread of the array was implanted with the intramuscular method of Chung et al.^22^. Briefly, a 6-0 suture was tied to the distal suture hole of the thread, and its needle was passed through the target tissue to pull the thread in until the eight contacts lay within the tissue. One thread was placed in each site. The threads were routed subcutaneously along the back, and the connector was fixed to the skull with dental cement. In one CYP mouse (CYP 3), a second EO array replaced the colonic array. Signals were recorded at 30 kHz with a CerePlex Direct system and a CerePlex µ headstage (Blackrock Neurotech) running Central Suite (v7.0.3). Bladder pressure was recorded through a polyethylene catheter (PE-50) implanted in the bladder dome, connected to a pressure transducer (BLPR2, World Precision Instruments), and sampled at 1 kHz in LabChart (ADInstruments) during continuous saline infusion (0.02 mL/min; Figure 1B). The two systems were synchronized with TTL pulses recorded by both.

#### Signal processing and behavior analysis

Bipolar signals were band-pass filtered at 350-7000 Hz. A 2-ms RMS envelope was computed for each bipolar pair and averaged over the pairs of each site, excluding pairs dominated by mains interference. Timings of voiding events were defined as EUS bursts detected from a 20-450 Hz envelope of the pair-averaged EUS signals and confirmed by visual inspection of the high-pass EMG. For the whole-muscle analyses (Figure 2), the EUS RMS was the mean of the two sides where both were recorded. The windows of each void were late filling (baseline, 30–10 s before burst onset), Pre (5 s before onset), the burst, and Post (5 s after burst offset). Voids whose baseline began less than 15 s after the previous burst offset were excluded, leaving 117 of 137 voids for analysis. The change in RMS of each window was its mean minus the baseline mean of the same void (Figure 2C). Bladder pressure was treated in the same way (Figure 2C). To measure the pressure dependence of each signal, a straight line was fitted to its RMS against bladder pressure (0.5-s bins) for each void, separately for the 30 s before burst onset (rising limb), the burst, and the 30 s after burst offset (falling limb). The slope of this line is shown in Figure S1D. A slope was calculated only when the phase contained at least four bins. Pressure-RMS trajectories (Figure 2D) show pressure and RMS from 30 s before to 40 s after burst onset, averaged over the voids of each mouse and over all voids of each group, and then smoothed with a 1.5-s moving mean. Inside each burst, active periods of the EUS were detected on the RMS envelope of each site (1-ms bins, smoothed over 5 ms) as stretches above a threshold set within the burst, 20% of the way from the median of the envelope to its 99th percentile; gaps shorter than 5 ms were merged, active periods shorter than 5 ms were discarded, and the gaps between active periods were taken as silent periods. The rate and duration of active periods, the duration of silent periods, and the fraction of the burst active were computed for each burst and averaged over the EUS sites of each mouse (Figure S1B, C). Control and CYP mice were compared over the voids with linear mixed models with a random intercept for mouse, fitted by restricted maximum likelihood (Satterthwaite degrees of freedom). Wilcoxon rank-sum tests on the mouse means are given in Data S1.

#### Spike sorting and validation

Spikes were sorted separately for each site (four bipolar channels) with custom MATLAB code that follows the classical sequence of threshold detection, clustering of waveform features, and template matching^41,42^. The noise SD of each channel was estimated from the median absolute value of the signal^43^, and events in which the signal on any channel exceeded 5 SD were detected, keeping only the largest crossing within 1 ms. The waveform of each event on the four channels (−0.6 to +1.2 ms around the peak) was reduced to eight principal components and clustered with a Gaussian mixture model^41,44^. The number of clusters was chosen by the Bayesian information criterion, and events whose posterior probability of belonging to their cluster was below 0.8 were left unassigned^45^. Because a mixture model tends to split one unit into several clusters, clusters with nearly identical templates (correlation > 0.95 and peak amplitudes within 25%) were merged. For the EUS, half of the events used to fit the model were drawn from voiding periods (10 s before to 20 s after each burst), so that units recruited only during voiding were represented in the model. Finally, events that were a secondary phase of a larger potential were removed, and potentials hidden by the overlap of two units were recovered by template subtraction and matching^41,46^.

All units were then reviewed and curated manually in Phy^47^. Curated units in which fewer than 2% of the interspike intervals were shorter than 2 ms were analyzed as single motor units^48^ (136 units; Figure S2); the remaining curated units (18) were analyzed together with the clusters labeled as multi-unit activity. Multi-unit clusters with a signal-to-noise ratio below 4 were excluded (15 of 178), and the detections left unassigned by the sorting were kept as one multi-unit cluster per site. Within EUS bursts, the potentials of many units overlapped in volleys recurring at 4–12 Hz, and few of the detected events could be assigned to single units (Figure S3A); EUS activity within bursts was therefore analyzed as multi-unit activity. The rhythm of these volleys was measured from the spectrum of the detection rate of each site (all threshold crossings, 5-ms bins; 2-s segments inside bursts and between voids, 30–10 s before onset) as the fraction of the 1–30-Hz power at 4–12 Hz (Figure S3A). The quality of the analyzed units is summarized in Figure S2, and the mice, recordings, and units in Table S1. One EUS site that could not be curated was excluded.

### Video recording and movement detection

Behavior was recorded with a side-view camera (DMK 22AUC03, The Imaging Source; 78 fps, 1,036 × 1,036 pixels) and a front-view camera with a 170° fisheye lens (ELP-USB500W05G-BL170, ELP; 1.5 fps), both controlled by Bonsai^40^ and aligned to the EMG through TTL pulses recorded in LabChart.

In the side view, ten points on the head and trunk (both ears, forehead, nose, shoulder, three spine points, hip, and tail base) were tracked in every third frame with a DeepLabCut model trained on hand-labeled frames26. Body speed was the median speed of the points, smoothed over 0.25 s. Movement began when body speed exceeded 20 pixels/s and ended when it fell below 12 pixels/s; bouts separated by less than 0.5 s were merged, and bouts shorter than 0.5 s were discarded. Side-view motion energy was the mean absolute difference between consecutive analyzed gray-scale frames (38 ms apart) in the grid cells (65 × 65 pixels) whose centers lay within 160 pixels of the body center (the median position of the ten points), minus the median difference in cells more than 320 pixels away, which removes changes in overall brightness.

Front-view motion energy was the mean absolute difference between consecutive gray-scale frames after normalizing the brightness and contrast of each frame, and movement was scored when it exceeded 1.2 times its level without movement in the recording. At this threshold, a median of 94% of the front-camera frame intervals scored as movement were accompanied by side-camera movement within 0.5 s (eight recordings, 23–100%). The mouse was considered to be moving when either camera detected movement. The 247 periods detected only by the front camera were validated manually, and the 57 judged not to be movement or unclear were discarded (Data S1).

Spontaneous movement onsets were onsets preceded by at least 3 s without movement whose ±5-s window did not overlap voiding (10 s before burst onset to 15 s after offset). Onsets first detected by the front camera were re-timed on the side-view motion energy, as the last time before its peak at which it had stayed within 2 robust SD of the preceding 3 s for 0.3 s (median error on 75 side-camera onsets, 0.04 s, vs 0.41 s for the front-camera time). Onsets of movement detected by the side camera and of movement detected only by the front camera were pooled, because their responses did not differ significantly (Data S1). Movement around voids (Figure 5B) was taken from the side camera alone, because front-view motion energy also captures movement that accompanies voiding, such as that of the tail. The side camera alone gave the same group difference in onset rate (Data S1).

The voiding camera (C930e, Logitech, 15 fps) viewed the filter paper from below under ultraviolet light (Black-24BLB, ADJ Lighting; 365 nm). Urine spots were detected automatically from color changes on the paper and verified manually, by an observer. A spot within 5 s of an EUS burst was counted as the void of that burst, and the latency was the time from burst onset to the first frame with urine.

### Quantification and statistical analysis

#### Single unit analysis

Peri-void firing rates were computed in 0.5-s bins from 30 s before to 30 s after burst onset and averaged over voids. Each unit’s firing in three periods (5 s before onset, during the burst, and 5 s after offset) was compared with late filling (30–10 s before onset) across voids (Wilcoxon signed-rank test, p < 0.05). Units excited in one or more periods were assigned to the excited period with the highest peak of the smoothed mean rate. Other units were classed as inhibited or non-responding. Firing across the voiding cycle was binned in 18 phase bins (void onset, 0°; next onset, 360°; EUS burst time left out). The preferred phase and vector strength of each unit were the circular mean of its mean spike phase in each cycle, and units whose phases were concentrated across cycles (Rayleigh test, p < 0.05) were classed as phase-locked. The cycle modulation of each unit was the maximum minus the minimum of its phase-binned rate. Firing between voids was measured from 15 s after the previous burst offset to 10 s before the next onset and, in windows matched across mice (Figure S4A–H), in the 30–10 s before onset, in 20–80% of each voiding cycle, and in five equal fractions of the cycle. Units with a spike in at least half of the 1-s bins were classed as showing inter-void firing.

#### Movement analysis

Bladder pressure, the EMG RMS of each site (mV), and the side-view motion energy (percentage of the recording’s 99th percentile) were averaged in 0.1-s bins over the spontaneous onsets of each mouse, and the response was the mean over 0–1 s after onset minus the mean over 3–1 s before onset. A unit was movement-responsive when the difference between its firing rate during movement and during quiet periods (no movement within 0.5 s), outside voiding, exceeded that of its spike counts circularly shifted by at least 60 s (200 shifts, two-sided p < 0.05). Movement-onset firing rates (0.5-s bins, −5 to +5 s) were computed for the responsive units of mice with at least five onsets. The movement modulation of each unit was the maximum minus the minimum of its onset-aligned rate (0.25-s bins, smoothed with a 0.75-s moving average). To compare the modulation of unit activity between voiding and movement, the peak firing rate of each unit was measured in 10-s windows around void onset and movement onset (0.5-s bins, 1.5-s moving average; for the EUS, the burst, whose spikes are multi-unit, was left out), and the movement–voiding index was calculated as (movement peak − voiding peak)/(movement peak + voiding peak). Inter-void firing during quiet periods was classified in the same way from the quiet 1-s bins only.

#### Statistics

Analyses were performed in MATLAB R2023b, and pose estimation and video processing in Python (DeepLabCut 3.0, OpenCV). Measures of single units and multi-unit clusters were compared between groups with Wilcoxon rank-sum tests. Paired measures of the same units or the same mice were compared with Wilcoxon signed-rank tests. Proportions of units were compared using Fisher’s exact test for units pooled within each group. The composition of all response types was compared with the extension of Fisher’s exact test to more than two categories (Fisher–Freeman–Halton test). Firing-rate time courses around voids and movement onsets were compared with a two-way repeated-measures ANOVA (group × time bin) with units as subjects and the Greenhouse–Geisser correction. The main effect of group and the group × time interaction are reported in the text, and the full output (F values, degrees of freedom, and Greenhouse–Geisser epsilon) is given in Data S1. Post hoc tests in 2-s bins around voids and 0.5-s bins around movement onsets were Bonferroni-corrected. The mean of these time courses over units is shown as population firing. Because the units of a mouse are not independent, linear mixed models (restricted maximum likelihood) and binomial mixed models with a random intercept for mouse, and rank-sum tests on mouse means or medians, are given in Data S1.

Whole-muscle EMG and bladder pressure (Figures 2 and S1C, D) were compared between groups with linear mixed models over the voids with a random intercept for mouse (restricted maximum likelihood, Satterthwaite degrees of freedom). Within a group, the change from baseline, the difference between two windows or two sites of the same void, and the slope on bladder pressure were tested against zero with the same model containing only an intercept. Rank-sum tests on the mouse means are given in Data S1. Measures of each mouse (Figures 5A–C and S1A) were compared with Wilcoxon rank-sum tests over mice.

Values are mean ± SEM over mice unless stated otherwise, and movement measures are medians over mice or units. Tests were two-sided, and p < 0.05 was considered significant. Statistical details, including n and what n represents, are given in the figure legends, and the results of every test are listed in Data S1.

## SUPPLEMENTAL INFORMATION

Document S1. Figures S1–S5 and Table S1.

Data S1. Statistical tests underlying Figures 1–5, S1, and S3–S5, and the movement detection, related to Figures 1–5 and S1–S5.

**Figure S1.**
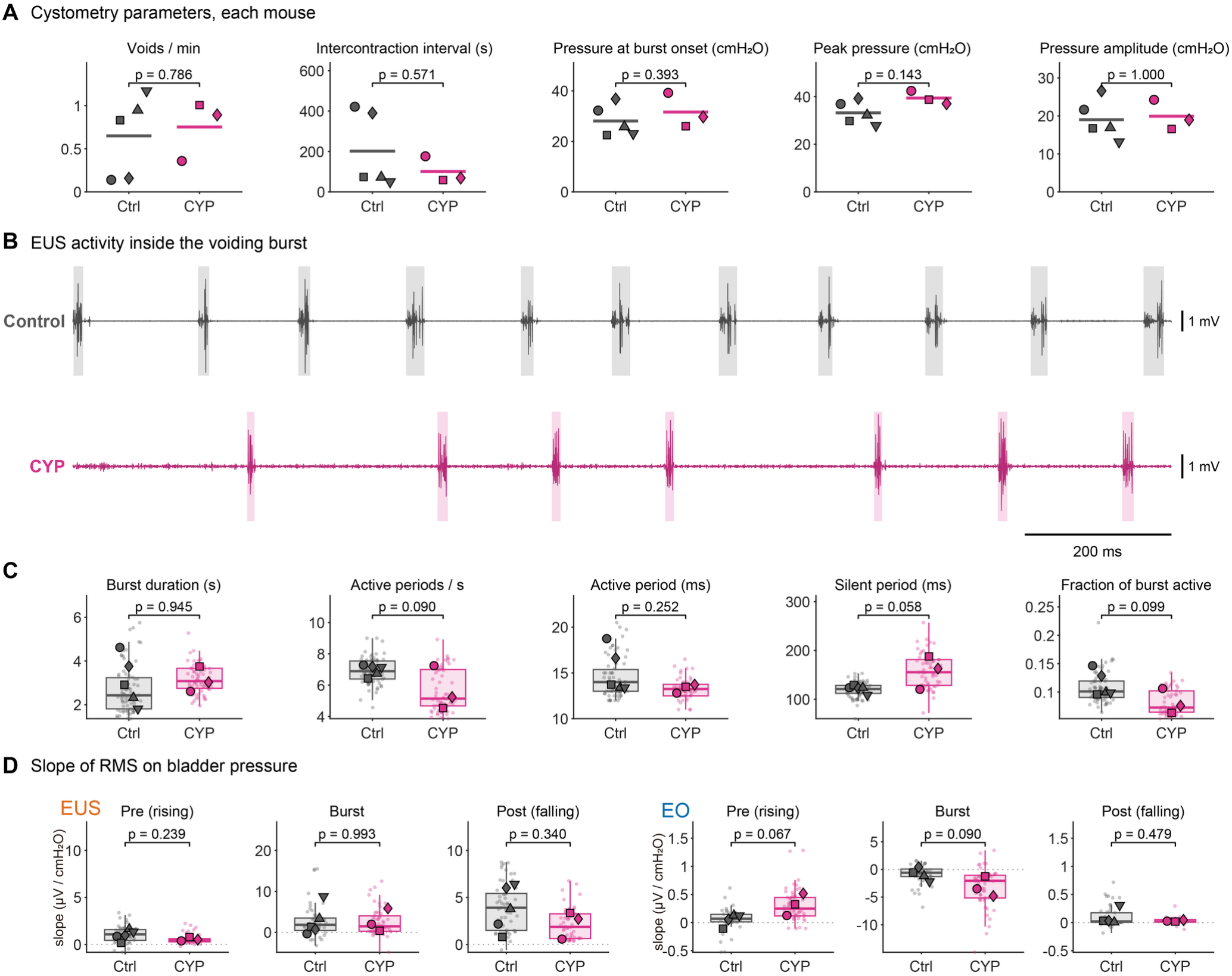
Cystometry of each mouse, EUS activity inside the voiding burst, and the pressure dependence of EMG amplitude. **(A)** Voids per minute, intercontraction interval, pressure at burst onset, peak pressure, and pressure amplitude (peak minus the lowest pressure between voids) of each mouse; symbols, mice; lines, group means; p, Wilcoxon rank-sum test. **(B)** EUS EMG (350-7000 Hz) in the middle 1.5 s of a voiding burst of a control and a CYP mouse; shaded, active periods (Methods). **(C)** Burst duration, active periods per second of burst, duration of active and silent periods, and fraction of the burst active, of each void (EUS sites of a mouse averaged). **(D)** Slope of RMS on bladder pressure (0.5-s bins) of each void in the 30 s before burst onset (rising limb), during the burst, and in the 30 s after burst offset (falling limb), EUS and EO. **(C, D)** Small dots, voids; large symbols, mean of each mouse (symbols as in A); boxes, quartiles of the voids of each group (whiskers, 1.5 times the interquartile range); p, Control vs CYP, linear mixed model over the voids with mouse as a random intercept. Control, gray (n = 5 mice; EO, 4); CYP, magenta (n = 3). Related to Figure 2.

**Figure S2.**
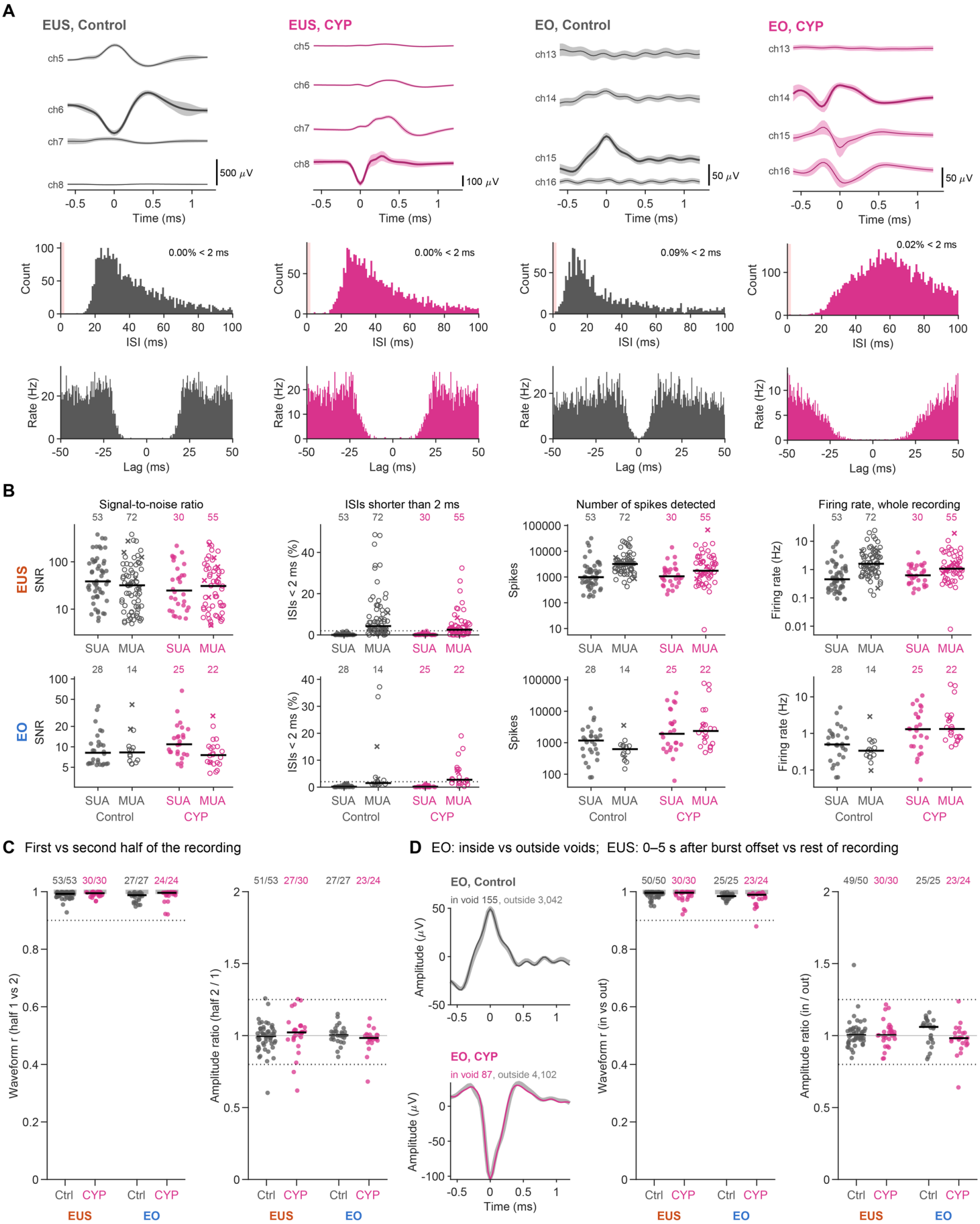
Isolation quality and waveform stability of the single motor units, and the multi-unit clusters. **(A)** Example units of each muscle and group: mean waveform ± SD on the channels of the muscle (top), interspike-interval histogram (middle), and autocorrelogram (bottom). **(B)** Every analyzed single unit (SUA, filled) and every multi-unit cluster (MUA, open): signal-to-noise ratio, percentage of interspike intervals shorter than 2 ms (dotted line, the 2% criterion for single units), number of spikes, and firing rate over the whole recording; lines, medians; numbers, units or clusters. **(C)** Waveform stability across the recording: correlation between the mean waveforms of the first and second half of the recording, and the ratio of their peak-to-peak amplitudes; gray bars, correlation expected from sampling alone; dotted lines, r = 0.90 and amplitude ratio 0.80 and 1.25; numbers, units within these limits/units. **(D)** Waveforms during voiding: EO, spikes inside voids vs outside; EUS, spikes in the 5 s after burst offset vs the rest of the recording outside bursts; left, an example EO unit of each group; right, correlation and amplitude ratio as in C. EUS spikes inside voiding bursts are not used in A, C, and D. Single units: EUS, 53 units from 5 control mice and 30 from 3 CYP mice; EO, 28 and 25 units from 3 mice each. Multi-unit clusters (signal-to-noise ratio ≥ 4): EUS, 72 and 55; EO, 14 and 22. Control, gray; CYP, magenta. Related to Figure 3.

**Figure S3.**
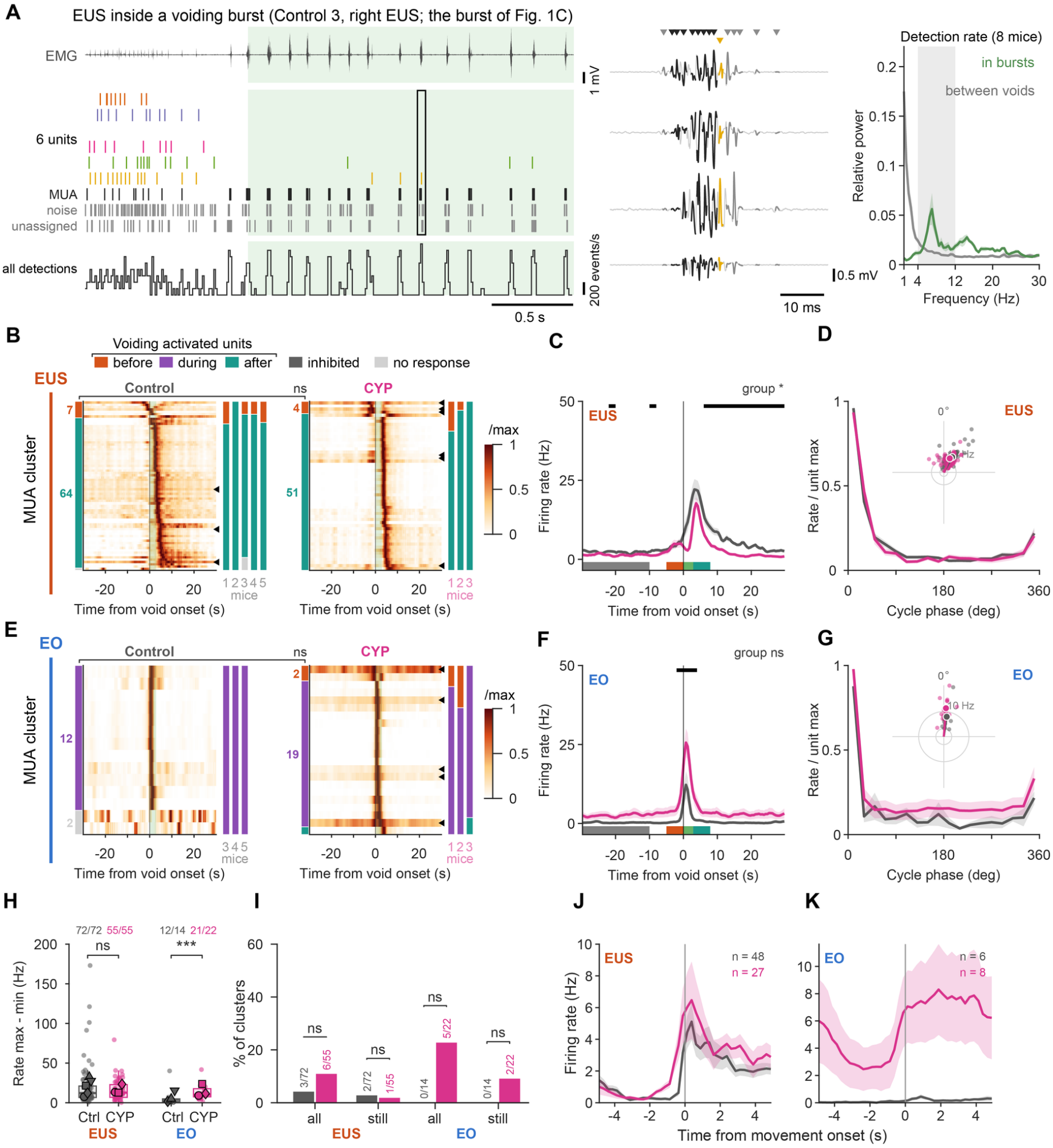
EUS activity inside voiding bursts, and multi-unit activity. **(A)** EUS activity inside a voiding burst (the burst of Figure 1C). Left, 1 s before to 2 s after burst onset (green, burst): one 350–7000-Hz channel; the spikes of the sorting, one row per analyzed single unit (colors as in Figure 1C) and one row each for the multi-unit clusters, the clusters labeled noise, and the detections left unassigned; bottom, the rate of all detections. Middle, the four bipolar channels during one volley, every detection drawn in its color (as in Figure 1C) and marked above (top row, single units; bottom row, other detections). Right, spectrum of the detection rate inside voiding bursts and between voids, relative power over 1–30 Hz, mean ± SEM over mice (15 EUS sites, 8 mice); gray band, 4–12 Hz. The power at 4–12 Hz was higher inside bursts than between voids (Wilcoxon signed-rank test over mice), with a peak at 7 Hz. **(B–K)** The analyses of Figures 3–5 applied to the multi-unit clusters (EUS, 72 clusters from five control mice and 55 from three CYP mice; EO, 14 from four and 22 from three). **(B, E)** Every cluster around void onset, as Figure 3C, E. **(C, F)** Population firing, as Figure 3F, H. **(D, G)** Firing over the voiding cycle, as Figure 3G, I. **(H)** Cycle modulation, as Figure 3J. **(I)** Clusters with inter-void firing, as Figure 4B. **(J, K)** Movement-onset firing of the clusters excited during movement, mean ± SEM. Because a cluster contains an unknown number of motor units, firing rates of clusters are not compared between groups in the text. Statistics as in Figures 3 and 4. *p < 0.05, ***p < 0.001; ns, not significant. Control, gray; CYP, magenta. Related to Figures 3–5.

**Figure S4.**
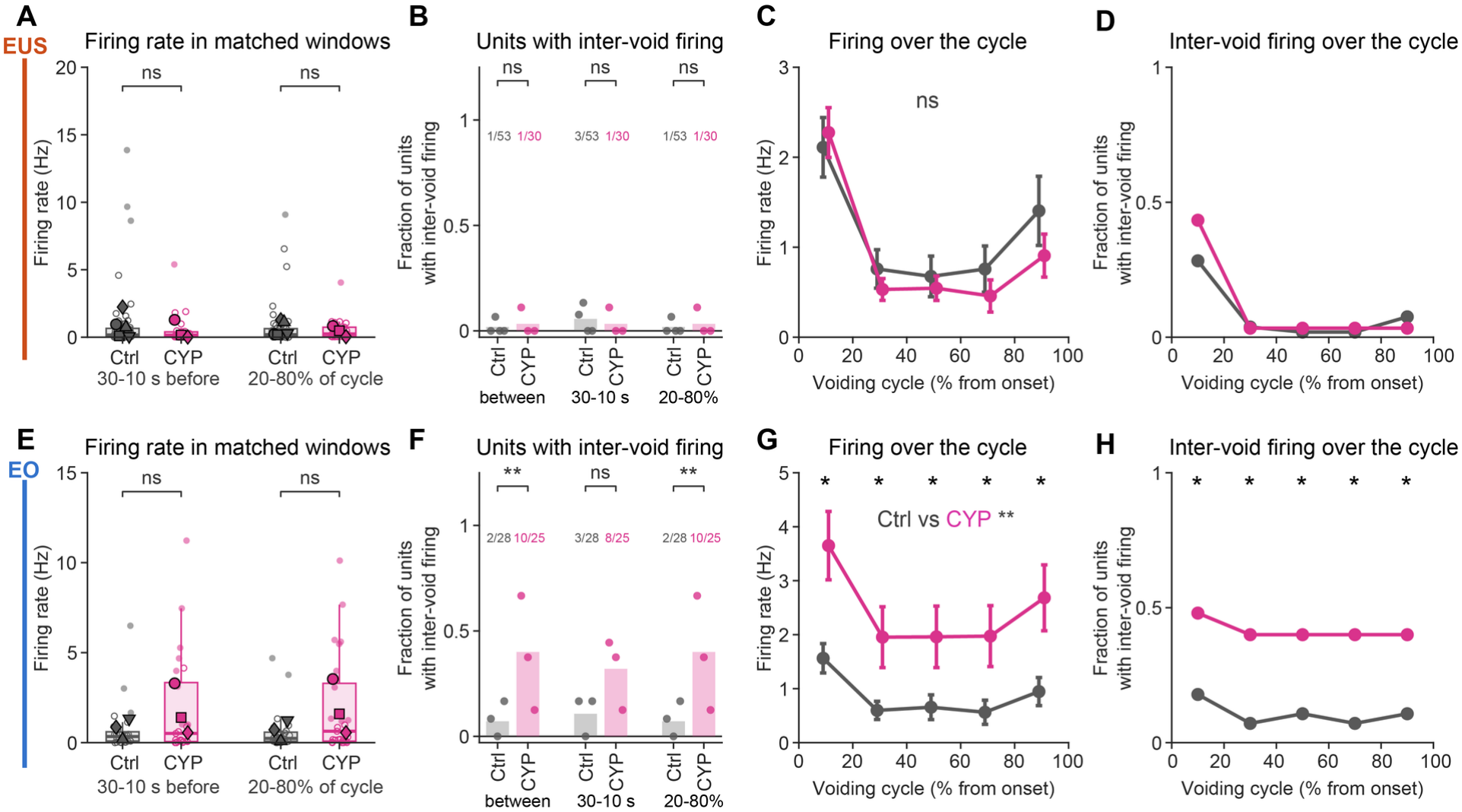
Firing between voids in windows matched across mice. EUS **(A–D)** and EO (E–H). **(A, E)** Firing rate of each unit in the 30–10 s before void onset (left) and in 20–80% of the voiding cycle (right); boxes, quartiles (whiskers, 1.5 times the interquartile range); small dots, units; filled dots, units that fired in at least half of the 1-s bins of the same period; large symbols, mean of each mouse’s units. Wilcoxon rank-sum test on the units. **(B, F)** Fraction of units with inter-void firing in the whole inter-void interval, in the 30–10 s before onset, and in 20–80% of the cycle; bars, units pooled; dots, mice with at least three units; numbers, units with inter-void firing/all units. Fisher’s exact test on the pooled units. **(C, G)** Firing rate over the voiding cycle in fifths, mean ± SEM over units; Ctrl vs CYP, main effect of group (two-way repeated-measures ANOVA with units as subjects; F values in Data S1); asterisks, fifths with a group difference (Bonferroni-corrected post hoc tests). **(D, H)** Fraction of units with inter-void firing in each fifth (units pooled); Fisher’s exact test, uncorrected. *p < 0.05, **p < 0.01; ns, not significant. Control, gray; CYP, magenta. Related to Figure 4.

**Figure S5.**
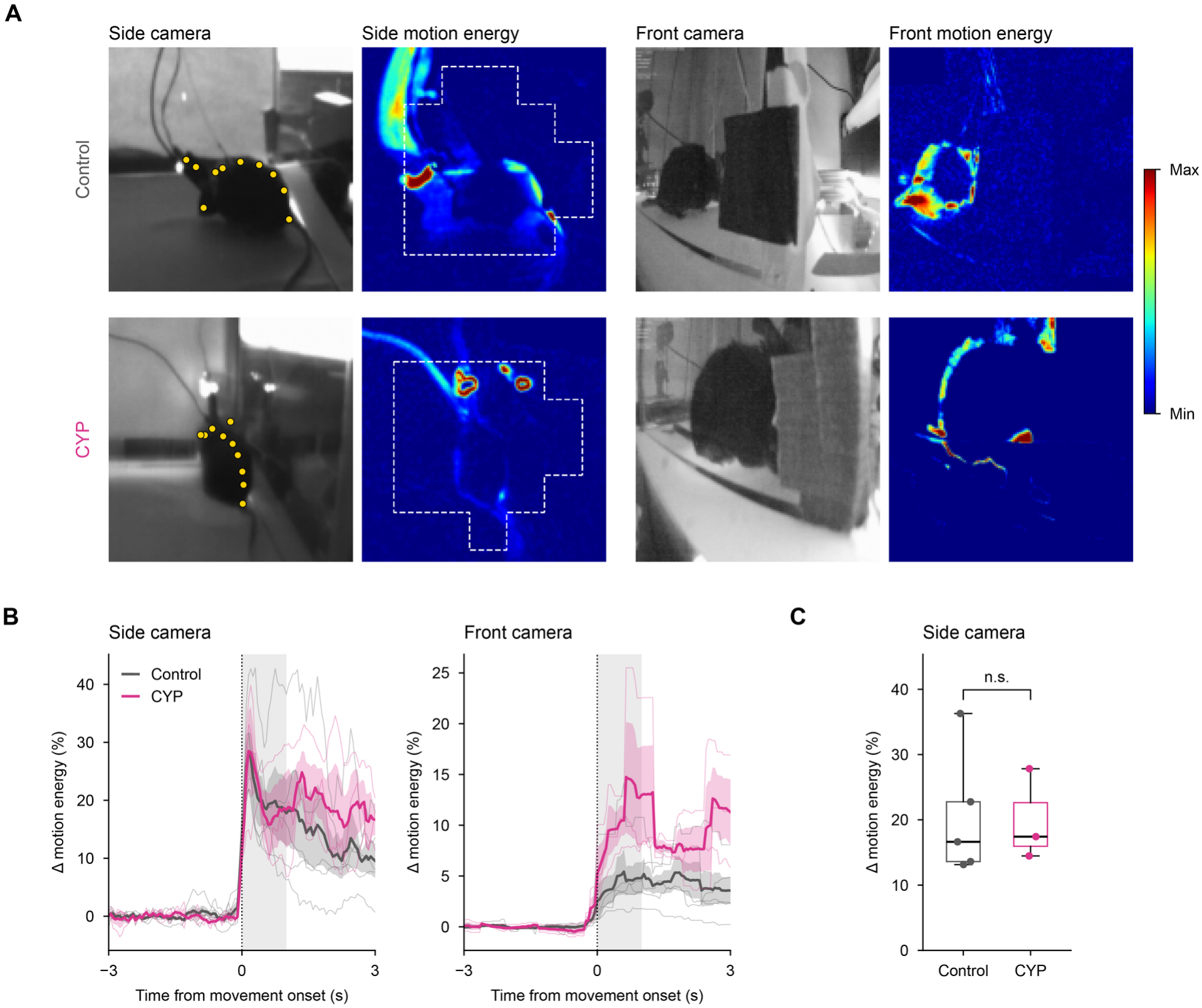
Spontaneous movement onset detection in control and CYP mice. **(A)** A control mouse (top) and a CYP mouse (bottom) at a movement onset. From left: side-camera frame with ten head and trunk points tracked by DeepLabCut; side-camera motion energy (dashed line, area used for the side-view motion energy); front-camera frame; front-camera motion energy. Motion energy maps, 0–1 s after the onset minus the 3–1 s before. **(B)** Change in motion energy (% of the 99th percentile of each recording) around the movement onsets of Figure 5, side and front cameras, mean ± SEM over mice; thin lines, mice; gray band, the 0–1 s window of C. **(C)** Change in side-view motion energy at onset (0–1 s after minus 3–1 s before) of each mouse; boxes, quartiles (line, median; whiskers, 1.5 times the interquartile range). Wilcoxon rank-sum test over mice. Control, gray (n = 5 mice, 204 onsets); CYP, magenta (n = 3, 44 onsets). ns, not significant. Related to Figure 5.

**Table S1.**
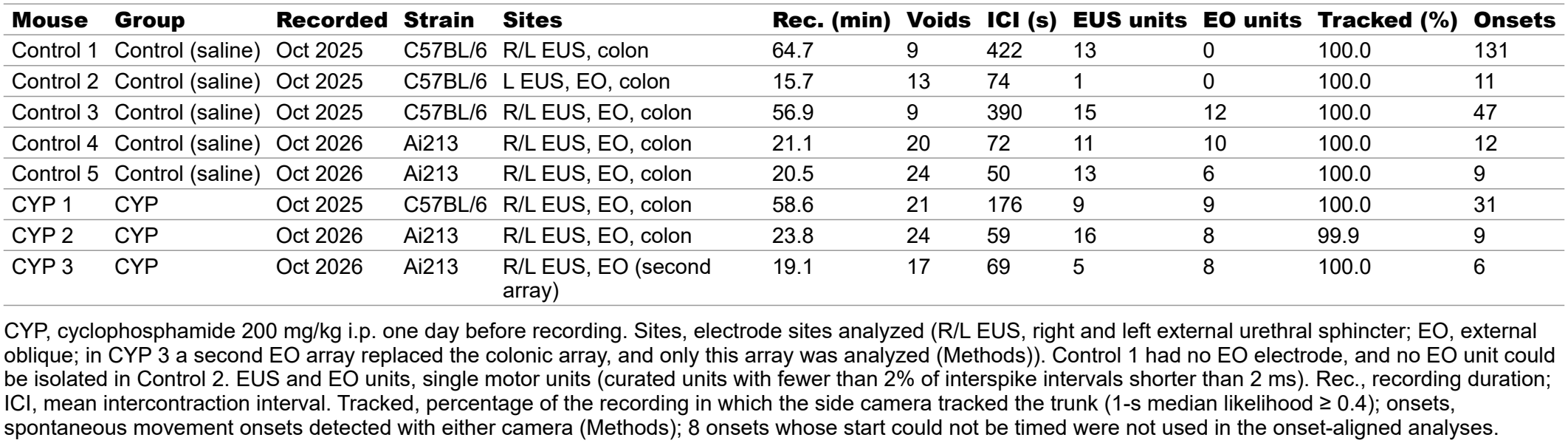
Mice, recordings, and units analyzed. Related to Figures 2-5. CYP, cyclophosphamide 200 mg/kg i.p. one day before recording. Sites, electrode sites analyzed (R/L EUS, right and left external urethral sphincter; EO, external oblique; in CYP 3 a second EO array replaced the colonic array, and only this array was analyzed (Methods)). Control 1 had no EO electrode, and no EO unit could be isolated in Control 2. EUS and EO units, single motor units (curated units with fewer than 2% of interspike intervals shorter than 2 ms). Rec., recording duration; ICI, mean intercontraction interval. Tracked, percentage of the recording in which the side camera tracked the trunk (1-s median likelihood ≥ 0.4); onsets, spontaneous movement onsets detected with either camera (Methods); 8 onsets whose start could not be timed were not used in the onset-aligned analyses.

