## Supplemental Figures for "Motor-unit organization of the pelvic organs during voiding"


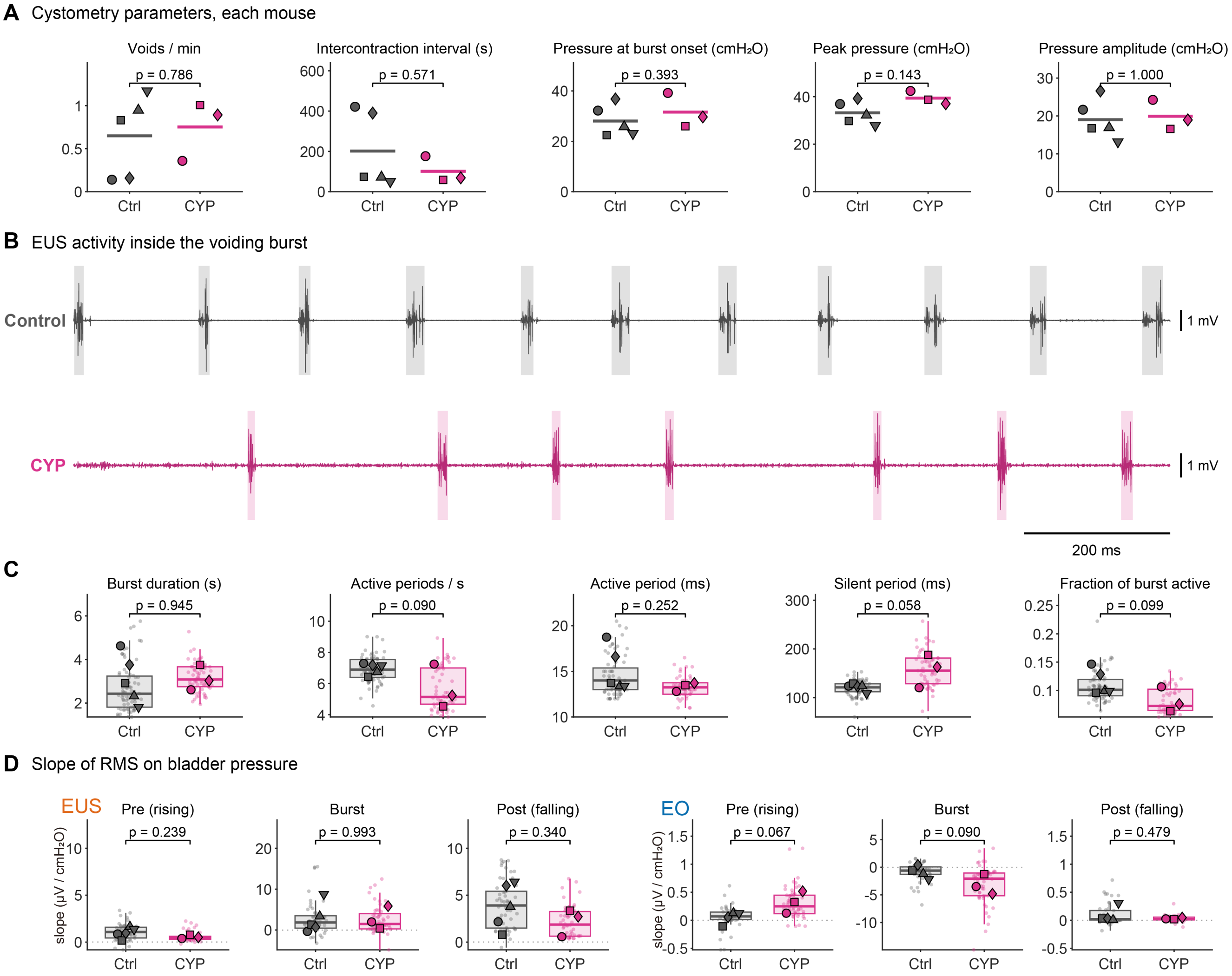


**Figure S1. Cystometry of each mouse, EUS activity inside the voiding burst, and the pressure dependence of EMG amplitude.** **(A)** Voids per minute, intercontraction interval, pressure at burst onset, peak pressure, and pressure amplitude (peak minus the lowest pressure between voids) of each mouse; symbols, mice; lines, group means; p, Wilcoxon rank-sum test. **(B)** EUS EMG (350-7000 Hz) in the middle 1.5 s of a voiding burst of a control and a CYP mouse; shaded, active periods (Methods). **(C)** Burst duration, active periods per second of burst, duration of active and silent periods, and fraction of the burst active, of each void (EUS sites of a mouse averaged). **(D)** Slope of RMS on bladder pressure (0.5-s bins) of each void in the 30 s before burst onset (rising limb), during the burst, and in the 30 s after burst offset (falling limb), EUS and EO. **(C, D)** Small dots, voids; large symbols, mean of each mouse (symbols as in A); boxes, quartiles of the voids of each group (whiskers, 1.5 times the interquartile range); p, Control vs CYP, linear mixed model over the voids with mouse as a random intercept. Control, gray (n = 5 mice; EO, 4); CYP, magenta (n = 3). Related to Figure 2.

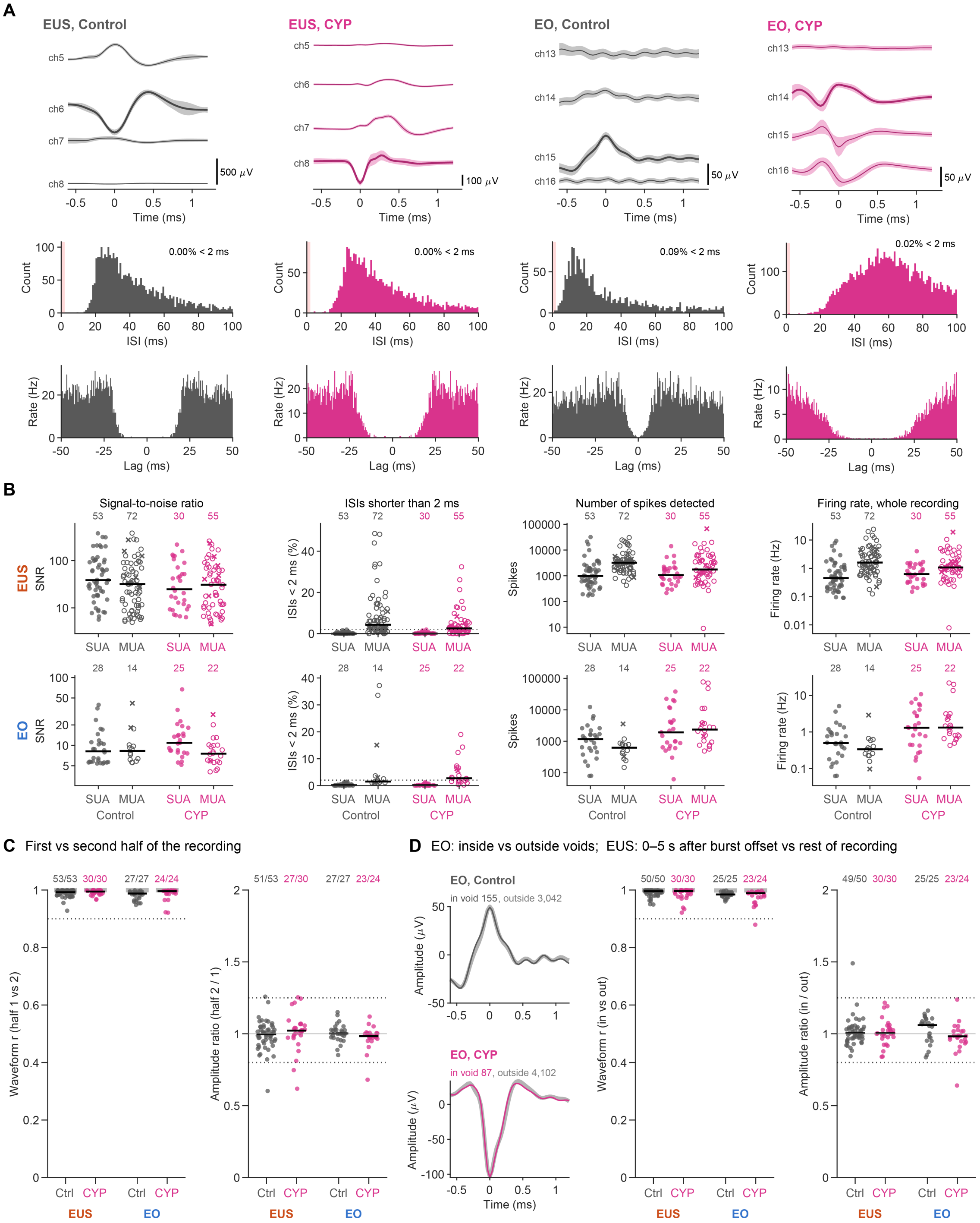


**Figure S2. Isolation quality and waveform stability of the single motor units, and the multi-unit clusters.** **(A)** Example units of each muscle and group: mean waveform ± SD on the channels of the muscle (top), interspike-interval histogram (middle), and autocorrelogram (bottom). **(B)** Every analyzed single unit (SUA, filled) and every multi-unit cluster (MUA, open): signal-to-noise ratio, percentage of interspike intervals shorter than 2 ms (dotted line, the 2% criterion for single units), number of spikes, and firing rate over the whole recording; lines, medians; numbers, units or clusters. **(C)** Waveform stability across the recording: correlation between the mean waveforms of the first and second half of the recording, and the ratio of their peak-to-peak amplitudes; gray bars, correlation expected from sampling alone; dotted lines, $r = 0.90$ and amplitude ratio 0.80 and 1.25; numbers, units within these limits/units. **(D)** Waveforms during voiding: EO, spikes inside voids vs outside; EUS, spikes in the 5 s after burst offset vs the rest of the recording outside bursts; left, an example EO unit of each group; right, correlation and amplitude ratio as in C. EUS spikes inside voiding bursts are not used in A, C, and D. Single units: EUS, 53 units from 5 control mice and 30 from 3 CYP mice; EO, 28 and 25 units from 3 mice each. Multi-unit clusters (signal-to-noise ratio ≥ 4): EUS, 72 and 55; EO, 14 and 22. Control, gray; CYP, magenta. Related to Figure 3.

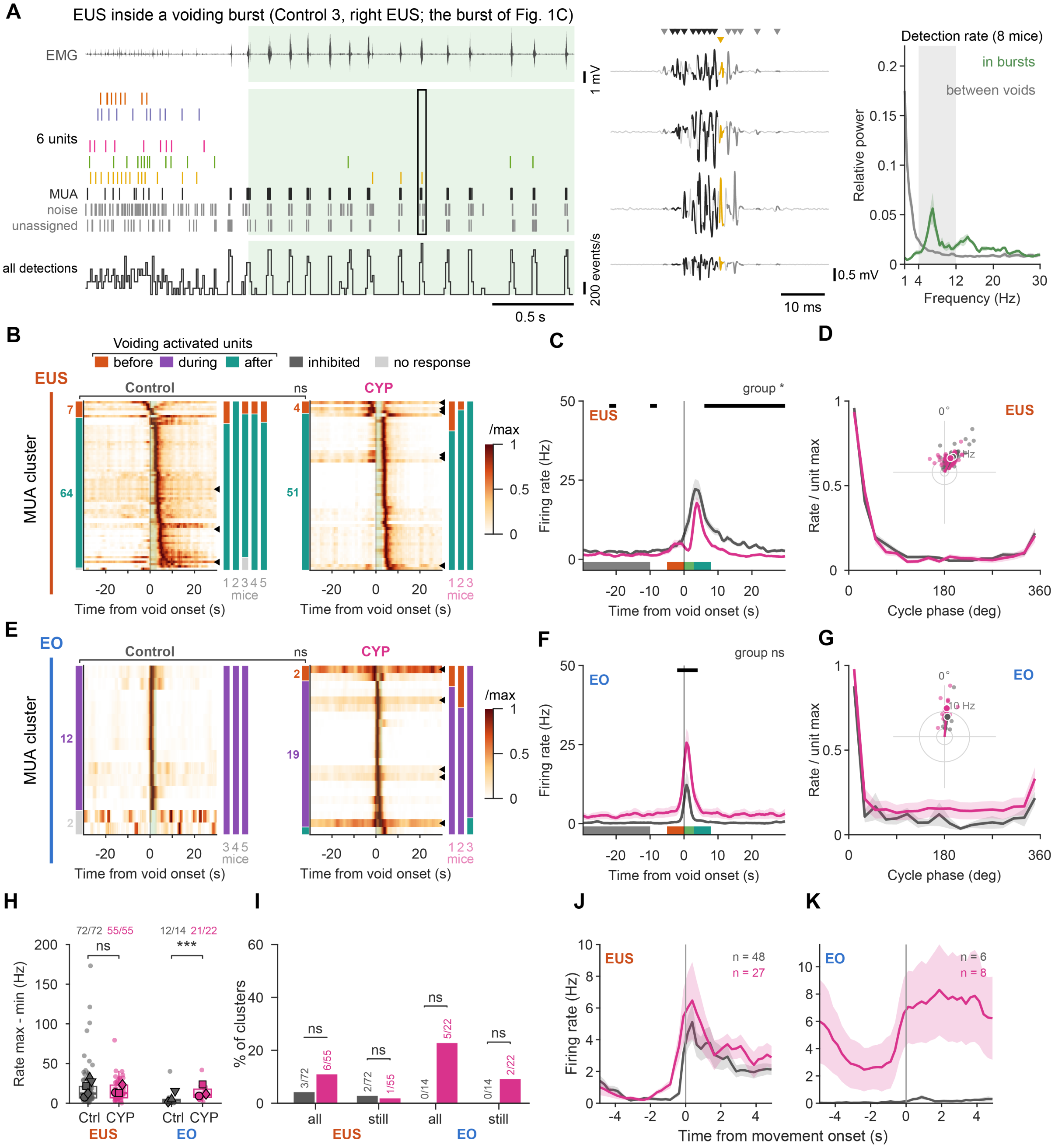


**Figure S3. EUS activity inside voiding bursts, and multi-unit activity.** **(A)** EUS activity inside a voiding burst (the burst of Figure 1C). Left, 1 s before to 2 s after burst onset (green, burst): one 350–7000-Hz channel; the spikes of the sorting, one row per analyzed single unit (colors as in Figure 1C) and one row each for the multi-unit clusters, the clusters labeled noise, and the detections left unassigned; bottom, the rate of all detections. Middle, the four bipolar channels during one volley, every detection drawn in its color (as in Figure 1C) and marked above (top row, single units; bottom row, other detections). Right, spectrum of the detection rate inside voiding bursts and between voids, relative power over 1–30 Hz, mean ± SEM over mice (15 EUS sites, 8 mice); gray band, 4–12 Hz. The power at 4–12 Hz was higher inside bursts than between voids (Wilcoxon signed-rank test over mice), with a peak at 7 Hz. **(B–K)** The analyses of Figures 3–5 applied to the multi-unit clusters (EUS, 72 clusters from five control mice and 55 from three CYP mice; EO, 14 from four and 22 from three). **(B, E)** Every cluster around void onset, as Figure 3C, E. **(C, F)** Population firing, as Figure 3F, H. **(D, G)** Firing over the voiding cycle, as Figure 3G, I. **(H)** Cycle modulation, as Figure 3J. **(I)** Clusters with inter-void firing, as Figure 4B. **(J, K)** Movement-onset firing of the clusters excited during movement, mean ± SEM. Because a cluster contains an unknown number of motor units, firing rates of clusters are not compared between groups in the text. Statistics as in Figures 3 and 4. *$p < 0.05$, ***$p < 0.001$; ns, not significant. Control, gray; CYP, magenta. Related to Figures 3–5.

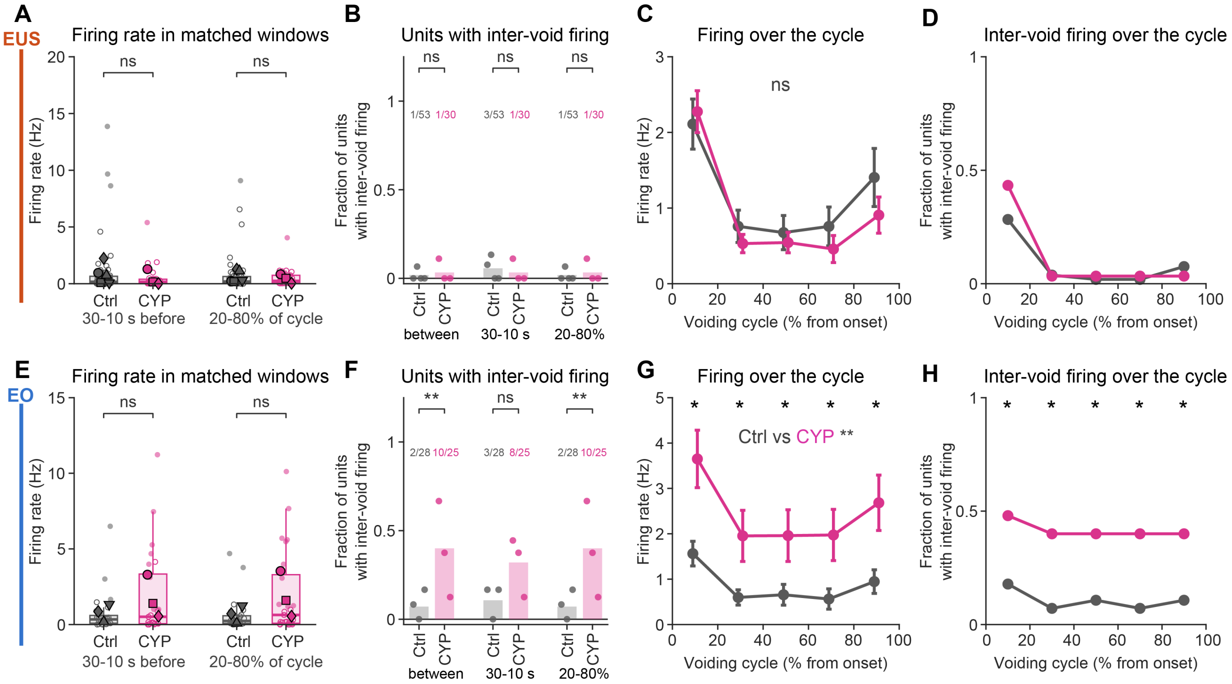


**Figure S4. Firing between voids in windows matched across mice.** EUS **(A–D)** and EO (E–H). **(A, E)** Firing rate of each unit in the 30–10 s before void onset (left) and in 20–80% of the voiding cycle (right); boxes, quartiles (whiskers, 1.5 times the interquartile range); small dots, units; filled dots, units that fired in at least half of the 1-s bins of the same period; large symbols, mean of each mouse’s units. Wilcoxon rank-sum test on the units. **(B, F)** Fraction of units with inter-void firing in the whole inter-void interval, in the 30–10 s before onset, and in 20–80% of the cycle; bars, units pooled; dots, mice with at least three units; numbers, units with inter-void firing/all units. Fisher’s exact test on the pooled units. **(C, G)** Firing rate over the voiding cycle in fifths, mean ± SEM over units; Ctrl vs CYP, main effect of group (two-way repeated-measures ANOVA with units as subjects; F values in Data S1); asterisks, fifths with a group difference (Bonferroni-corrected post hoc tests). **(D, H)** Fraction of units with inter-void firing in each fifth (units pooled); Fisher’s exact test, uncorrected. $*p < 0.05$, $**p < 0.01$; ns, not significant. Control, gray; CYP, magenta. Related to Figure 4.

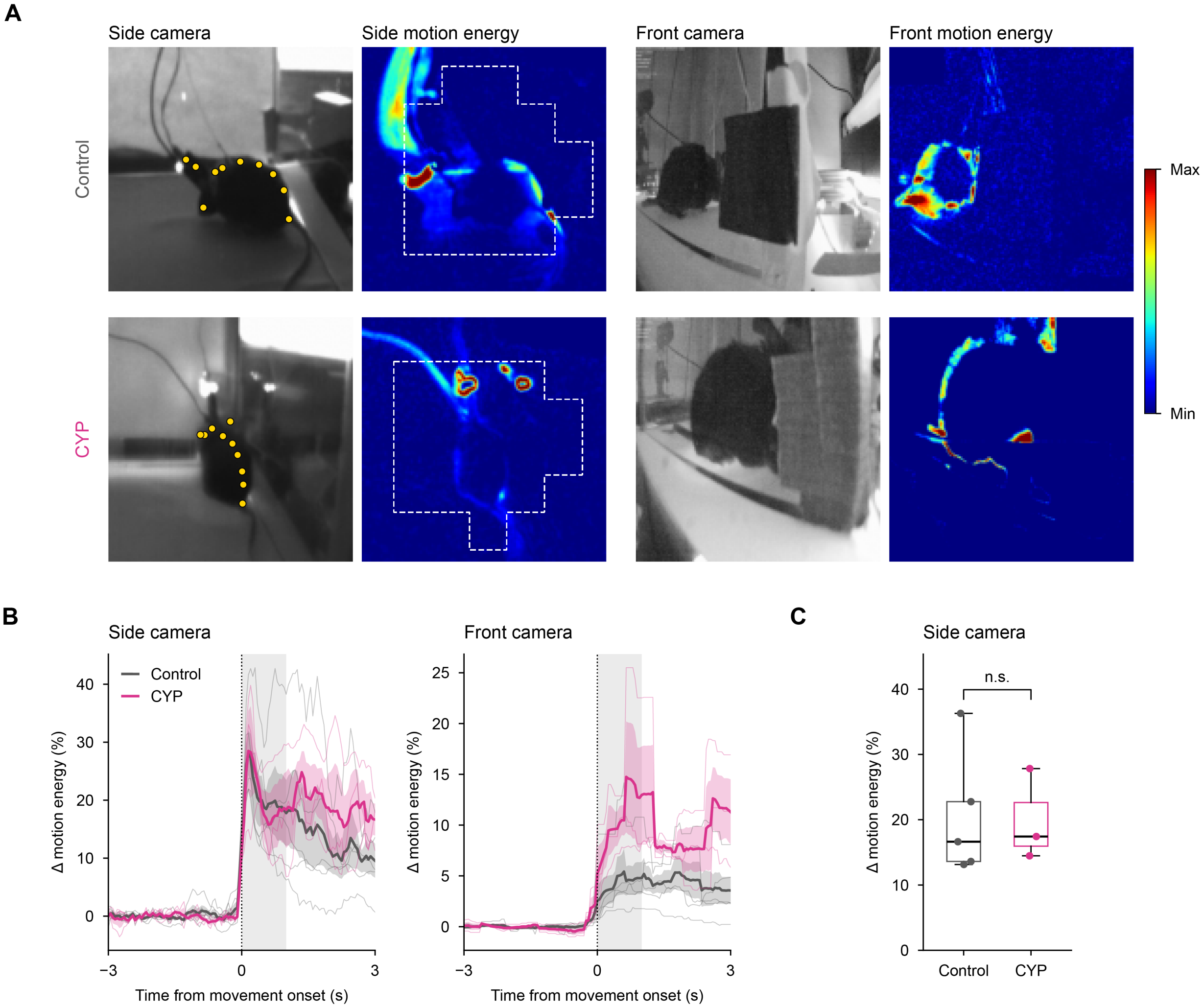


**Figure S5. Spontaneous movement onset detection in control and CYP mice.** **(A)** A control mouse (top) and a CYP mouse (bottom) at a movement onset. From left: side-camera frame with ten head and trunk points tracked by DeepLabCut; side-camera motion energy (dashed line, area used for the side-view motion energy); front-camera frame; front-camera motion energy. Motion energy maps, 0–1 s after the onset minus the 3–1 s before. **(B)** Change in motion energy (% of the 99th percentile of each recording) around the movement onsets of Figure 5, side and front cameras, mean ± SEM over mice; thin lines, mice; gray band, the 0–1 s window of C. **(C)** Change in side-view motion energy at onset (0–1 s after minus 3–1 s before) of each mouse; boxes, quartiles (line, median; whiskers, 1.5 times the interquartile range). Wilcoxon rank-sum test over mice. Control, gray ($n = 5$ mice, 204 onsets); CYP, magenta ($n = 3$, 44 onsets). ns, not significant. Related to Figure 5.

**Table S1. Mice, recordings, and units analyzed. Related to Figures 2-5.**

| Mouse | Group | Recorded | Strain | Sites | Rec. (min) | Voids | ICI (s) | EUS units | EO units | Tracked (%) | Onsets |
|---|---|---|---|---|---|---|---|---|---|---|---|
| Control 1 | Control (saline) | Oct 2025 | C57BL/6 | R/L EUS, colon | 64.7 | 9 | 422 | 13 | 0 | 100.0 | 131 |
| Control 2 | Control (saline) | Oct 2025 | C57BL/6 | L EUS, EO, colon | 15.7 | 13 | 74 | 1 | 0 | 100.0 | 11 |
| Control 3 | Control (saline) | Oct 2025 | C57BL/6 | R/L EUS, EO, colon | 56.9 | 9 | 390 | 15 | 12 | 100.0 | 47 |
| Control 4 | Control (saline) | Oct 2026 | Ai213 | R/L EUS, EO, colon | 21.1 | 20 | 72 | 11 | 10 | 100.0 | 12 |
| Control 5 | Control (saline) | Oct 2026 | Ai213 | R/L EUS, EO, colon | 20.5 | 24 | 50 | 13 | 6 | 100.0 | 9 |
| CYP 1 | CYP | Oct 2025 | C57BL/6 | R/L EUS, EO, colon | 58.6 | 21 | 176 | 9 | 9 | 100.0 | 31 |
| CYP 2 | CYP | Oct 2026 | Ai213 | R/L EUS, EO, colon | 23.8 | 24 | 59 | 16 | 8 | 99.9 | 9 |
| CYP 3 | CYP | Oct 2026 | Ai213 | R/L EUS, EO (second array) | 19.1 | 17 | 69 | 5 | 8 | 100.0 | 6 |

CYP, cyclophosphamide 200 mg/kg i.p. one day before recording. Sites, electrode sites analyzed (R/L EUS, right and left external urethral sphincter; EO, external oblique; in CYP 3 a second EO array replaced the colonic array, and only this array was analyzed (Methods)). Control 1 had no EO electrode, and no EO unit could be isolated in Control 2. EUS and EO units, single motor units (curated units with fewer than 2% of interspike intervals shorter than 2 ms). Rec., recording duration; ICI, mean intercontraction interval. Tracked, percentage of the recording in which the side camera tracked the trunk (1-s median likelihood $\geq 0.4$); onsets, spontaneous movement onsets detected with either camera (Methods); 8 onsets whose start could not be timed were not used in the onset-aligned analyses.
